# Automated High-Throughput Biodegradation Testing Device

**DOI:** 10.64898/2026.11.30.769924

**Authors:** Alex Zappi, Sejal Gupta, Jignesh S. Mahajan, Gabriel da Silva Sousa, Eduardo Marinho Batalha, Solane Hilloury Oliveira da Silva, Nadia Sofia Oliveira Cunha, Adriana da Silva Nunes, Ademir Castro e Silva, Kristala L. J. Prather, Bradley D. Olsen

## Abstract

Plastic biodegradation is a multivariate process governed by microbial community, polymer chemistry, and degradation dynamics, yet existing assays tend to probe a narrow slice of this space, being slow, low-throughput, and often inconsistently standardized. This scarcity of comparable, quantitative data constrains machine-learning and enzyme-engineering applications. To address this bottleneck, an automated, high-throughput device for monitoring microbial biodegradation was developed and applied to combinatorial consortia screening and field bioprospecting. Using vertical clear-zone assays, this device continually images 490 samples within a standard incubator. An ML-assisted pipeline extracts quantitative degradation rates. Applying this device, over 100 biodegradation profiles were generated in a single two-week batch, revealing consortium composition as a tunable lever on degradation rate — accelerating the degradation of some polymers while inhibiting others. A field deployment in Parintins, Brazil further demonstrated portability for *in situ* bioprospecting, isolating three novel plastic-degrading consortia from 33 Amazonian samples screened against 7 commercial polymers.

## 1. Introduction

Over the past century, the production of plastics has skyrocketed, leading to increasing quantities of plastic waste in the environment. Over 400 million metric tons (Mt) of plastics are produced every year, and estimates suggest that over 800 Mt/yr will be produced by 2050.^1,2^ With nearly 80% of plastics produced ending up in landfills or the natural environment, the need for more sustainable materials and material management becomes increasingly urgent.^3,4^ The biological degradation of polymers has gained attention in recent years.^5^ Organisms exhibiting the ability to enzymatically fragment and mineralize plastics are ubiquitous in the environment and can be harnessed for controlled degradation.^5–7^ Researchers are increasingly focused on developing degradable polymer structures and discovering new environmental isolates and metabolic pathways.^6,8–10^

Current biodegradation assays slow these discoveries due to long testing times and unstandardized conditions.^11–13^ Traditional biodegradation testing methods can take anywhere from a month to over a year, creating a major bottleneck for new developments.^14,15^ Additionally, with the advent of machine learning prediction models and synthetic biology-driven enzyme engineering, there is a growing need for large experimental datasets to guide design and validation.^16–18^ Many biodegradation assays currently exist, measuring a wide array of degradation conditions.^9,11,12^ CO_2_ mineralization tests are widely used for their ability to quantify full degradation of polymers into biomass and CO_2_ (ASTM 5338, ISO 14855, etc.).^19–21^ Mass-loss assays in soil or liquid conditions are common methods, degrading bulk plastics over long periods of time.^19,22,23^ Though useful for understanding polymer mineralization and bulk fragmentation, respectively, these assays are often relatively slow, difficult to run with high throughput, and lack standardization of degrading consortia, which can be highly variable.^8,14,15,23^ These traditional biodegradation testing methods can take anywhere from a month to over a year, creating a major bottleneck for data acquisition.^14,15^

One method that can address these concerns is the clear-zone assay.^24,25^ This method uses suspended polymer particles in solid growth media agar as the sensing medium. When inoculated onto the agar, polymer-degrading microorganisms release depolymerases which break down the suspended polymer, increasing the transparency of the agar. Fransen, Av-Ron et al. demonstrated the amenability of this technique to high-throughput analysis using 12-well plates and a gantry sampling device^26^ that can read up to six plates at a time.^26^ Though this greatly increased throughput from prior techniques and opened up the possibility of new studies, it still required human intervention to transfer plates from the incubator into the imaging device. To address this limitation, Av-Ron et al. developed an automated platform to image six 12-well plate samples within a standard incubator, increasing temporal resolution significantly but still subject to limited throughput due to the imaging geometry. Additionally, the radial orientation of clear-zone spread in 12-well plates limited the tests to certain species and culture medium combinations due to irregular growing patterns and biofilm formations overlapping with the clear-zone.^27^

To overcome this organism-scope limitation, a fully autonomous device was built around 490 vertically-oriented clear-zone samples in spectrophotometer cuvettes. Decoupling colony growth from the clear-zone readout — the colony sits at the top of the cuvette while degradation is measured along the vertical axis below it — removes the constraint that has restricted prior high-throughput clear-zone assays to species forming compact, symmetrical, non-biofilm-associated colonies. Any organism that grows on solid medium can now be screened, regardless of colony morphology, biofilm formation, or spreading behavior, expanding the diversity of microbes amenable to high-throughput screening by orders of magnitude. The vertical geometry additionally permits larger inoculum volumes and deeper sampling paths, shortening time-to-detection and improving sensitivity, and full automation of image acquisition and analysis delivers hundreds of degradation profiles at high temporal resolution without human intervention.

## 2. Description of Device

This device is comprised of a stack of seven disks that each hold 70 clear-zone samples (Figure 1). These disks are rotated by a motor to align each sample with cameras and backlights that are held on shelves at each level. This entire device fits into a standard incubator and can operate at specific temperatures and levels of humidity as needed for the degrading culture. Throughout a run, images of samples can be taken as frequently as every one to three minutes, depending on the number of loaded samples. Every custom part can be made cheaply using a 3D printer and a laser cutter, increasing accessibility. The entire device is operated locally with a Raspberry Pi which controls the motor, sensor, backlights, and cameras. In total, the device can be constructed for ∼$1075 of materials within a 1-2-week span.

**Figure 1:**
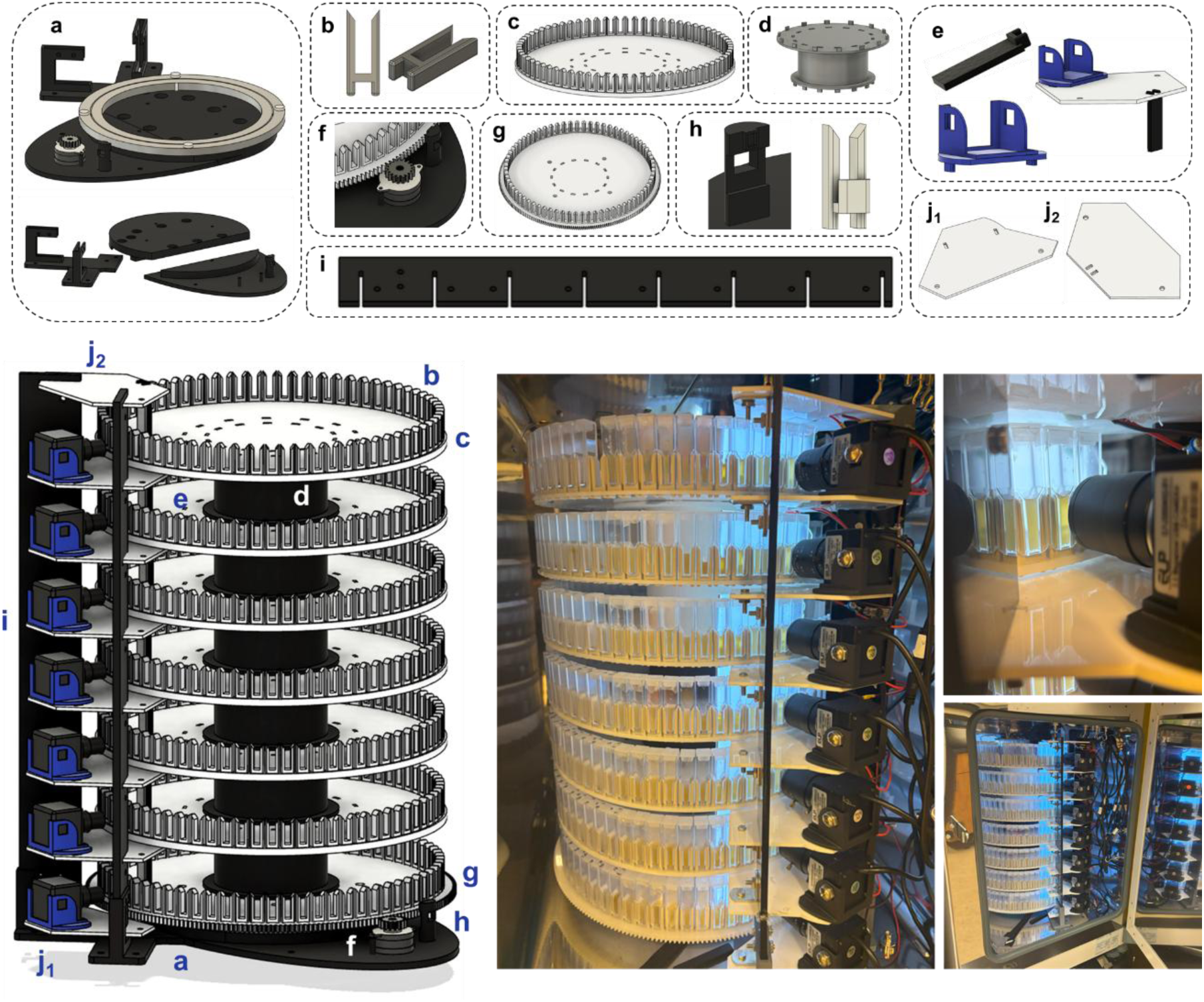
The vertical clear zone device can analyze hundreds of extracellular enzymatic degradation samples simultaneously. It is comprised of seven disks stacked on top of a base (a) comprised of three separately-printed parts. Seventy sample cuvette holders (b) fit into grooves on seven acrylic disks (c). These plates are held together by specialized connectors (d). Each disk is aligned with a camera and a backlight that are supported by corresponding shelves (e). The entire stack is rotated by a motor (f) to align each sample to a camera during imaging. The motor interlocks with teeth on the bottom disk (g). For rotational calibration, a hall sensor is used to detect a magnet attached to a sample holder on the bottom disk (h). The shelves are supported by acrylic supports (i). The top and bottom shelves only support a light source and camera, respectively (j).

## 3. Image-Based Clear-Zone Analysis

At maximum capacity, the vertical clear zone device can hold 490 samples and make measurements every three minutes. This high temporal resolution, long-term stability, and throughput exceed existing biodegradation testing methods and allow for precise degradation profiling, expanding the scope of visualization. The amount of data generated also demands automated analysis; therefore, automated integrated intensity profiling and image segmentation guided by machine learning approaches are used to identify the center of each sample and extract shading curves which show the height-dependent pixel intensity over time. Detailed degradation profiles can be generated by calculating the integrated change in brightness over time; the degradation profiles are empirically fit with a modified Gompertz curve to extract key parameters, including a biodegradation rate for comparison to other samples. A user interface was developed for image analysis, allowing the user to easily define settings and preferences and autonomously perform analysis with live updates.

### 3.1 Image collection

Clear-zone samples are prepared by filling spectrophotometer cuvettes with media agar containing suspended polymer particles. These particles create turbidity, and their degradation can be measured when light is allowed to pass through after being broken down by enzymes secreted by microorganisms cultured on top of the media/polymer mixture (Figure 2a). During operation, the device aligns each sample to a camera and a backlight and takes an image (CAD model visualization in Figure S1). An example of these images is provided in Figure 2b, showing an uninoculated control and the formation of clear-zone in a sample containing *Pseudomonas stutzeri* and poly(1,4-butylene adipate) as well as an uninoculated control. The degradation of polymer is clearly visible with more light passing through the degraded region.

**Figure 2:**
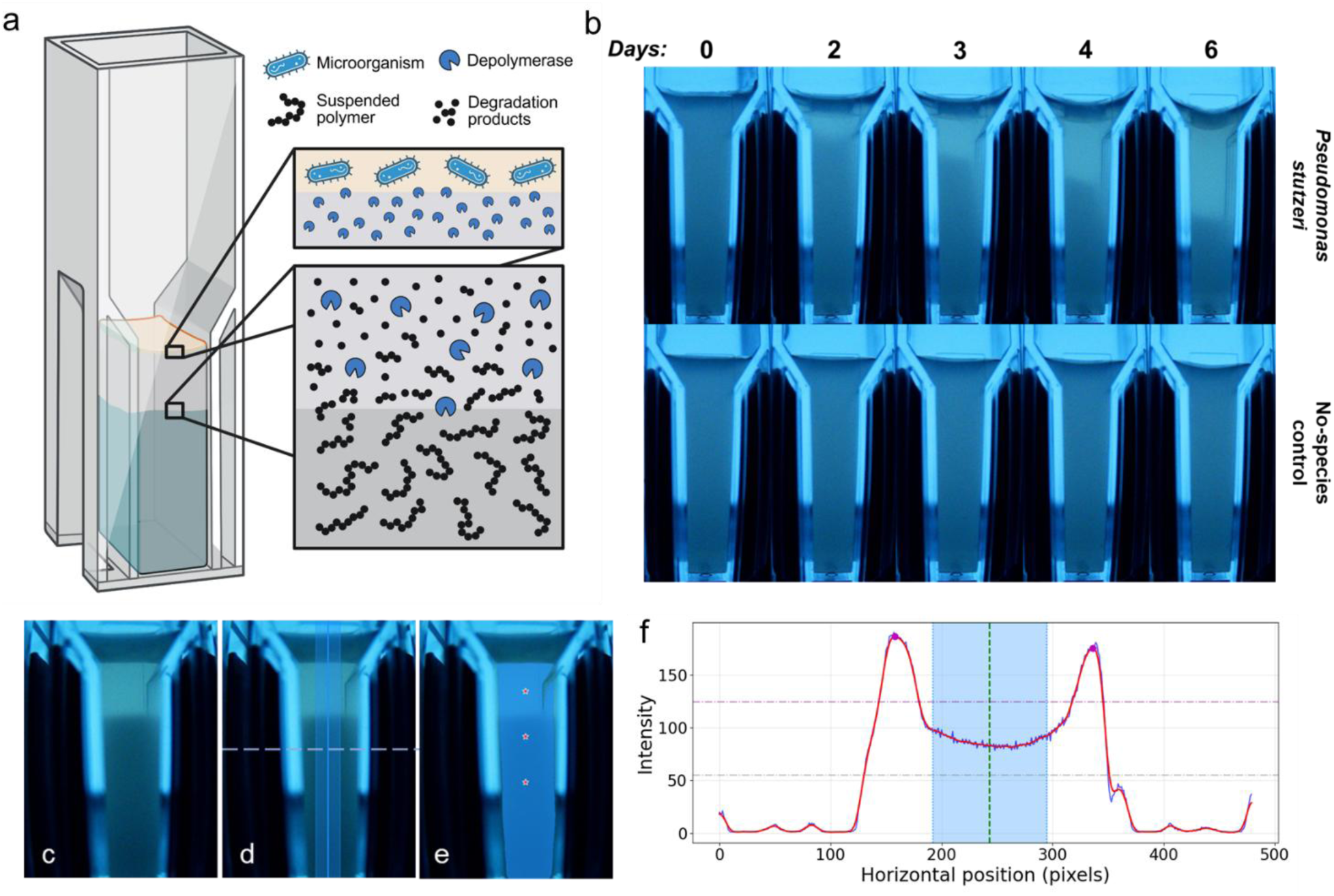
Sample layout and clear-zone formation with automated methods to process images. (a) Mechanistic diagram of clear-zone propagation throughout a spectrophotometer cuvette. Solid agar containing suspended polymer creates a cloudiness that disappears with degradation. Species grown on the surface secrete depolymerases that diffuse downward in the tub, creating a clear-zone [made with Biorender].^29^ (b) Example images of clear-zone spread using *P. stutzeri* and P14BA. (c) An automated center-detection method using an intensity profile (d) was created to quickly (∼1.1 seconds per image) identify the center regions of each sample. (e) An optional, slower (∼35.0 seconds per image) ML approach using the Segment Anything Model (SAM) can be used for finer-tuned visualization but is not required for downstream processing. (f) A horizontal slice of pixel intensity reveals high-intensity peaks caused by the wall of the cuvette. These can be used to identify the center of the sample.

To extract shading curves from every image, each sample’s center is located, and the image is cropped to a vertical slice from which pixel intensity is averaged across each horizontal level of the slice. Despite rotational calibration, minor fluctuations in the position of the sample in the image due to discretization in the stepper motor lead to small fluctuations in sample position, requiring additional image recognition techniques to improve precision. An automated process was developed to quickly identify the center region with one of two methods (Figure 2c-e). The first uses a horizontal intensity profile to identify characteristic features surrounding each sample area, and the second uses the first as an initial selection point to use the machine learning Segment Anything Model (SAM; Figure 2f).^28^ The first method on its own is fast and accurate (0.15 seconds per image) for identifying the center of each sample, but the addition of the SAM model provides slightly better aligned shades for each image.^28^ This is beneficial for smoothing time-lapse video creation showing clear-zone spread, but is much slower (∼35.0 seconds per image using a CPU; ∼1.5 seconds per image using a GPU, if available). A comparison of these processing rates and noise sensitivities is shown in Supporting Information Sections S2-S5 (Figures S2-S4).^28^

### 3.2 Shading curve generation and visualization

Once a center has been identified, the sample region can be trimmed as defined by the user in the UI for each camera. The image is then integrated to produce a vertical linecut of the horizontally-averaged pixel intensity, referred to as shading curve. Figure 3a shows a characteristic degradation shading curve, highlighting regions corresponding to the raw images. The light region with high intensity close to the surface is the region in which the polymer has degraded. Farther down is a transition phase in which the polymer is incompletely degraded. Finally, below this undegraded region is undegraded polymer that is darker, as light penetration is being limited. Depending on the concentration of the polymer and its properties, different intensities between degraded and undegraded regions can be observed. Additionally, while this image shows a diffusion-limited degradation condition, some species/polymer systems will show a reaction-limited degradation trend in which the entire sample will become lighter over time.^30,31^ Both of these conditions are encompassed in later plotting and statistical analysis steps.

**Figure 3:**
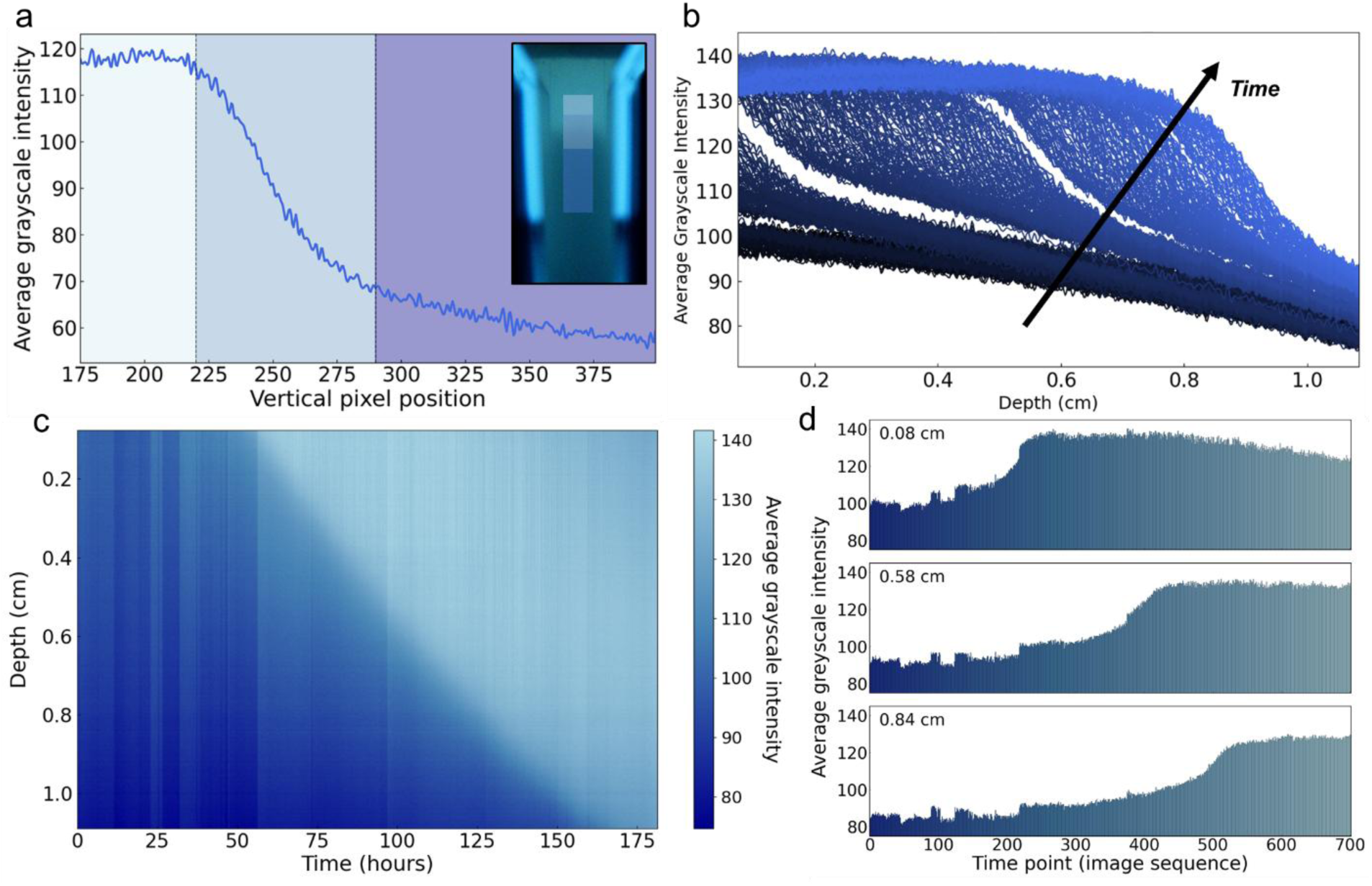
Biodegradation of each sample can be automatically visualized to uncover degradation trends and patterns. All images and plots in this figure are from P14BA being degraded by *Pseudomonas stutzeri*. (a) Shading curves show characteristic trends: a degraded, transition, and undegraded region. (b) Overlaid shading curves over every timepoint (dark colors represent earlier times) show characteristic patterns of clear-zone spread. (c) A high-density heatmap can encapsulate degradation behavior over time throughout a sample. (d) Bar plots displaying intensity profiles at a specific depth are also useful in understanding degradation and diffusion kinetics.

Using shade profiles, different visualizations can be produced for each sample automatically. The most direct method is to plot each shading curve on the sample plot over the entire run (Figure 3b). These plots, with later time points becoming a lighter shade of blue, show the raw increase in intensity as the clear-zone spreads, including the clearing profile of degradation. By using a heatmap, the intensity profile of every sample over time can be compiled (Figure 3c). The degraded and undegraded regions are clearly visible, and the speed of the degradation front is represented by the angle of the transition region. High-density bar plots can be made by displaying the average intensity at a particular height as a function of time (Figure 3d). These plots are generated automatically during analysis to help quantify the degradation of each sample, critically enabled by the high sampling frequency of the instrument.

### 3.3 Degradation profile and rate extraction

The lack of quantification has often limited the appeal of clear-zone biodegradation tests. A major contribution of this device and workflow is to provide a quantitative framework for these assays. Extracting quantitative degradation parameters enables statistically robust quantification of uncertainty in degradation rates and facilitates direct comparison across samples.

#### 3.3.1 Cumulative degradation quantification

The basis for quantification is the change in transmittance of a sample as a function of time. The shading curves for each sample are baseline corrected by subtracting by their corresponding control. The resulting difference plot is integrated to assign a total change in transmittance at every timepoint. This integrated value can be plotted as a function of time to create a net degradation profile, encapsulating the deviation in intensity of each sample in a unified plot. This degradation profile provides key information, such as the onset time of degradation and the rate of clear-zone spread. These plots are integrated again to output a “cumulative degradation index” (CDI) as a singular value. This number with arbitrary units provides a point of comparison among samples and a quantified measure for statistically significant degradation.

#### 3.3.2 Profile fitting and parameter extraction

The net degradation profile represents the total degradation profile of a sample over time, with an early lag phase, a log phase, and, depending on the sample, a final stationary phase. The time-range and slopes of these regions provide comparative quantitative metrics describing the nature of degradation for each sample. In order to extract these parameters, a modified form of the Gompertz equation was used to fit the data.^32,33^ A Gompertz curve is a sigmoid curve often used to represent biological systems, mainly used for microbial growth or population dynamics

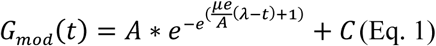

where is *A* an asymptote/maximum value representing a fully degraded region; *μ* is the maximum rate that quantifies the greatest speed of degradation for this sample; *λ* is the lag time which indicates the onset of degradation; and *C* is an additional term introduced here to account for minor differences in the initial intensity profile of the sample to the standard. Using the Gompertz fit, the degradation profiles can be quantified and compared (Figures 4a). The degradation rate represents the slope of the region in the central linear range and is not dependent on the onset of degradation, a term highly dependent on minute differences in the preparation of each sample (Figure 4b). Additionally, the Gompertz equation can be fit to incomplete degradation data, relevant to very slow degraders (Figure 4c). This process of curve fitting and parameter extraction is fully automated, with statistical tests among replicates. Reproducibility was verified across multiple independent batches, with Gompertz rate parameters showing consistent results across batches, confirming reproducible quantification across independent runs (Sections S6 and S7; Table S1 and Figure S5).

**Figure 4:**
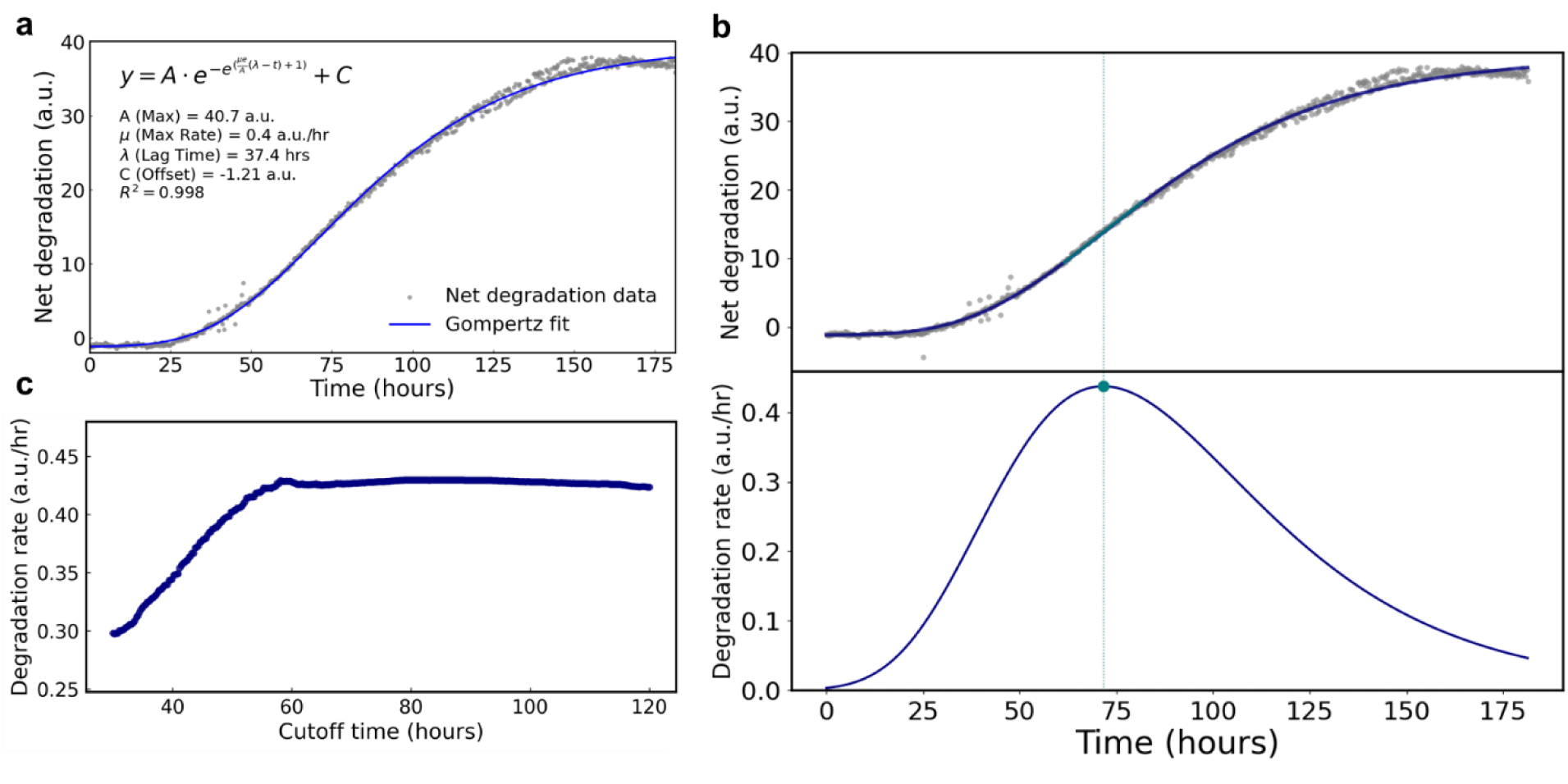
A modified Gompertz fit allows for key parameter extraction. (a) A Gompertz curve with an additional offset term provides an accurate fit for the trends found in clear-zone formation and spread. (b) By extracting a maximum rate, a quantitative measure of clear-zone spread can be used for comparison. (c) These fits can be reproducible over a range of completeness, shortening the length of runtime required to extract a reproducible rate.

## 4. Microbial consortia study

Studies of microbial consortia show that multiple organisms acting in concert can often dramatically accelerate the degradation rate of a polymer. Using this newly developed device, a study was performed using consortia built by selecting from among a set of five degrading bacteria applied to seven commercial plastics. The study is uniquely enabled by this device because the vertical clear zone orientation enables the growth of consortia without need to control the microorgainsims’ growth morphology. This entire experiment was performed in a single two-week run of the automated platform at 69% capacity and generated over 105 degradation profiles. This demonstrates the ability of this device to assess throughput-limited biodegradation testing. Developing polymer-degrading consortia is of growing interest to better understand the complex species-species interactions that occur in nature and to develop degrading consortia for industrial composting applications.^34–37^ Existing high-throughput clear-zone methods have been limited to a subset of microorganisms, specifically those that form highly-constrained, symmetrical, and non-biofilm forming colonies, to prevent overlap with clear-zones.^26^ Due to the vertical orientation of this method, colony morphology is no longer a limitation, and the amount of inoculum can be much higher, ensuring more stable growth and faster degradation.

For this multi-species biodegradation study, five species were selected based on evidence of extracellular degradation *Acidovorax facilis*, *Bacillus subtilis*, *Pseudomonas lemoignei*, *Pseudomonas stutzeri,* and *Rhodococcus ruber*.^27^ A set of seven polymers were selected, many of which have some evidence of biodegradation: poly(1,4-butylene adipate) (P14BA), poly(3-hydroxybutyrate) (P3HB), poly(ε-caprolactone) (PCL), poly(butylene adipate-co-terephthalate) (PBAT), poly(ethylene glycol succinate) (PEGS), poly(butylene succinate) (PBS), and poly(ethylene terephthalate) (PET)(molecular weights in Table S2; GPC traces in Figures S6-S12). Using a combinatorial selection of three-organism consortia as well as monocultures, the biodegradation of these polymers was tested (Figure 5).

**Figure 5:**
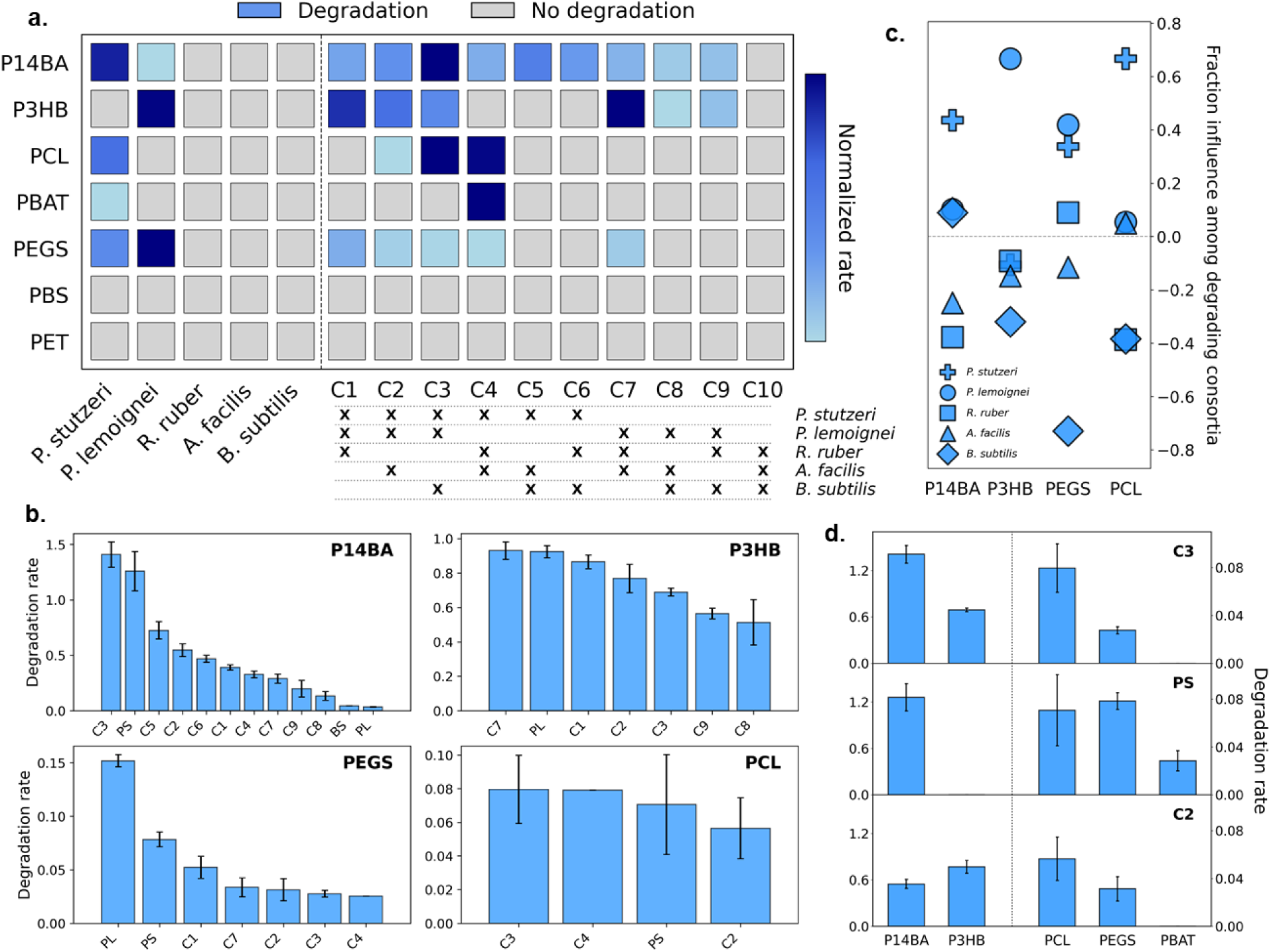
Consortia degradation study using the automated high-throughput biodegradation device. (a) The statistically-significant presence and rate of biodegradation was determined for each species/polymer pair. Selective degradation patterns were revealed based on consortia composition. (b) A comparison among all consortia degradation rates for each polymer identified key consortia/species with accelerated degradation capabilities (C3, PS, PL, and C2 being among these). (c) The influence of each species in degrading-consortia was determined as a deviation of each consortia containing that species versus the average. Principal degraders such as *P. lemoignei* and *P. stutzeri* accelerated degradation broadly while species that lacked individual degradation capabilities showed more varied effects. (d) Three high-performing degrading consortia/monocultures (C3, PS, and C2) were identified and compared.

The central finding of this experiment is twofold: consortium composition can accelerate biodegradation beyond what any constituent monoculture achieves — providing engineered consortia as a tunable lever for polymer degradation rate — and, equally, that the surrounding microbial community is a significant determinant of a polymer’s degradation behavior, underscoring the importance of community context for understanding and predicting environmental fate. PBAT illustrates this most clearly: only one monoculture produced detectable degradation, yet consortium C4 degraded it at a significantly increased rate, indicating that the combination unlocked activity absent in any single organism. PCL showed a complementary pattern, with consortia matching or exceeding the fastest monoculture and expanding the set of compositions capable of degrading it. The P14BA degradation rate varied several-fold across consortia sharing the same primary degrader (*P. stutzeri*), with C3 (*P. stutzeri*. *P. lemoignei*, and *B. subtilis*) significantly outperforming otherwise-equivalent consortia containing *A. facilis* or *R. ruber* — direct evidence that non-degrading community members modulate the activity of key degraders.

Acceleration is not universal. PEGS degradation was fastest in monoculture than in every consortium tested, demonstrating that community interactions can also inhibit degradation and that consortium design must be polymer-specific. Across the full panel, *P. stutzeri* and *P. lemoignei* remained the primary degraders (4/7 and 3/7 polymers in monoculture, respectively), and their presence was required for activity in every degrading consortium — but the rate achieved depended on which accessory organisms accompanied them. C2, C3, and C4 emerged as broadly capable mixes, each degrading four polymers at high rates and providing ready-made starting points for targeted degradation of mixed-polymer waste streams.

Together, these results reframe consortium design from a descriptive exercise into a rate-engineering problem: the identity of non-degrading community members is a controllable parameter that can be tuned to accelerate degradation of specific polymers, with obvious implications for industrial composting and mixed-waste bioremediation. Similarly, it is revealed that degradation is a function of the microbial community, so consortium-resolved profiling offers a route to anticipating how a material will behave across the varied microbial environments it may encounter after disposal.

## 5. Identification of Amazonian plastic-degrading consortia

To demonstrate the portability and field-readiness of the automated device, it was deployed to Parintins, Brazil — a municipality situated at the confluence of the Amazon River and Paraná do Ramos — to screen environmental isolates for plastic-degrading activity (Figure 6a). The Amazon basin harbors one of the most biodiverse ecosystems on Earth, yet the microbial taxonomy of its soils, waterways, and associated environments remains relatively underexplored. This combination of high biological diversity and limited prior characterization presents a compelling opportunity to discover novel degrading organisms and depolymerases not represented in existing enzyme databases.

**Figure 6:**
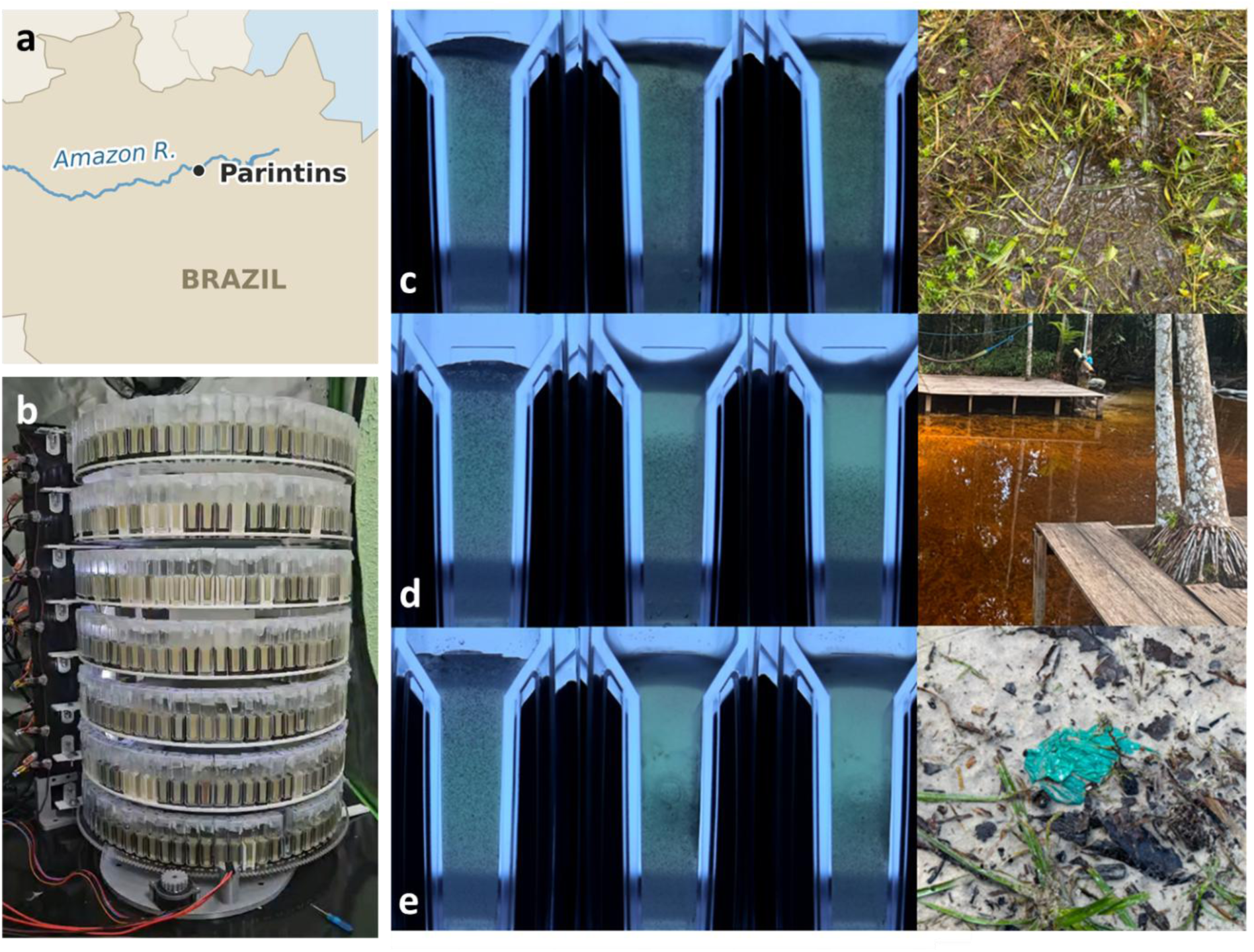
Images of the automated device in Parintins, Brazil, targeting plastic-degrading microorganisms in the Amazon. (a) Isolation location for all environmental samples used in this study (Parintins, Brazil). (b) Image of the device operating in Parintins, Brazil. (c, d, and e) Raw images of samples displaying degradation of P3HB and their corresponding isolation location in the Amazon (igapó soil, shoreline, and plastic sample, respectively).

Exploring this opportunity, 33 environmental isolates were collected from diverse habitats in an igapó during the January wet season — including riverbank soil, marshland, tributary water, and waste-associated surfaces — and screened against 7 commercial polymers of varying degradability within a 2.5-week span (Figure 6b). This throughput would not have been feasible using conventional respirometry or manual clear-zone methods within the constraints of a short-term field campaign. From this broad screen, three consortia demonstrated poly(3-hydroxybutyrate) (PHB) degradation capabilities: one isolated from marshland adjacent to the Amazon River, an igapó near Paraná do Ramos, and a third from a piece of waste plastic collected near the shoreline (Figure 6c-e). These results illustrate both the potential of underexplored environments to yield biodegradation activity and the practical utility of a low-cost, portable screening platform that can be operated outside of traditional laboratory infrastructure.

## 6. Conclusions

Unlike many adjacent fields in biology and materials science, polymer biodegradation has remained constrained by low-throughput assays and poorly specified microbial conditions, leaving fundamental mechanistic questions unresolved. The standardized, high-density datasets generated by the platform developed in this study address a core constraint on machine learning–assisted enzyme engineering: the scarcity of comparable, quantitative degradation rates with which to train and validate prediction models. By generating 490 reproducibly-quantified profiles per two-week run in a standard incubator, this workflow can supply the kind of dataset such models require, closing a gap that has limited the translation of *in silico* depolymerase and biodegradable polymer design. Automated image acquisition and segmentations yields quantitative rate parameters, reproducible across independent batches, and lower costs ($1.50 per sample) recasts biodegradation screening from a multi-month, low replicate exercise into a routine combinatorial measurement. Additionally, because the assay is agnostic to substrate identity, the same framework extends to any water insoluble particle, opening enzyme characterization, environmental contaminant degradation, and adjacent biocatalytic applications to comparable acceleration.

Two applications of this device, each completed within a two-week span, illustrate the mechanistic and exploratory directions that high-throughput biodegradation screening can now take. Across five species and seven polymers, over 100 degradation profiles were generated, resolving synergistic and inhibitory effects of non-degrading species on the rates at which primary degraders break down each polymer— interactions not predictable from monoculture behavior alone. Field deployment demonstrated robustness and portability; in Parintins, Brazil, 33 Amazonian environmental consortia were screened *in situ*, identifying three PHB-degrading consortia in two weeks. This establishes the device as an impactful advancement for bioprospecting at the source, capturing the ecological and biogeographic diversity of degrading communities in a manner that ex situ reconstitution cannot.

## 7. Methods

### 7.1 Device construction

This device can be fully constructed with access to a 3D printer and a laser cutter. A majority of the parts for this device are custom made. Any preassembled part or construction item is included in Table S3 with a supplier and price breakdown.

#### 7.1.1 Parts overview

Each disk is laser cut from acrylic and has holes that correspond to the sample holders and connectors between plates. Each sample holder is 3D-printed to fit standard semi-micro spectrophotometer cuvettes (1.5 mL minimum working volume). These cuvettes are common in many research labs, increasing accessibility. Disks are held together by 3D-printed connectors that correspond to holes in the disk and are printed with variable fill to promote sturdiness without sacrificing weight. On the 3D printed base, there is a holder for a hall sensor. Correspondingly, a specialized tube holder was designed to fit a magnet, used for rotational calibration with the sensor. The base is comprised of three separate 3D printed parts held together with magnetic bolts which hold the entire device to the bottom of the incubator. An industrial lazy-Susan fits onto this base which holds the entire stack of disks and allows for rotation. Rotation is powered by a motor that screws onto the base. A 3D printed gear attached to the motor interlocks with grooves cut into the bottom disk of the stack. On the top and bottom levels, specialized shelves are cut that hold an attachment for a camera for the bottom disk and a light source for the top disk; for every other level, these shelves have attachments that hold the camera for the plate above it and the light source for the plate below it. These shelves are supported by two ¾” laser-cut acrylic beams that hold the shelves from the side with corresponding bolts. Every piece described above is custom made by either 3D printing or laser cutting.

#### 7.1.2 Custom part manufacturing

Every custom part for this device was constructed using either a 3D printer or laser-cut acrylic. For 3D printing, a Prusa MK3 3D printer was used with standard 0.6 mm PLA filament. This includes sample holders, camera supports, base components, and plate connectors at 20% infill. Plate connectors were printed with variable filling (dense 50% infill at top and bottom slices for extended thin regions). Each disk and shelf were cut from 1/8” acrylic sheets, and the support beams were cut from ¼” acrylic sheets using a Epilog Laser Fusion M2.

#### 7.1.3 Device assembly

The three-part base can be bolted together using threaded magnets (Neodymium, encased and threaded, 0.2” thick, 0.63” OD; McMaster-Carr (McM) 3506K61) and serrated flange nuts (18-8 stainless steel, 8-32 thread size; McM 3776A381), holding together the base and securing the device to the incubator magnetically. An industrial lazy-susan (9” OD, Amazon B08GNQ229V) can be screwed into the base using plastic-tapping screws (1/2”, 0.322” OD, McM 92325A311) into the preprinted holes. The base plate can be held to the lazy-Susan using pan head screws (18-8 stainless steel; McM 91772A289) and hex nuts (18-8 stainless steel, 8-32 thread size; 91841A013). Before stacking the remaining disks, 490 sample holders can be securely attached to each of 7 disks in precut holes. A custom connector can be placed (larger side up) on top of the base plate, and on top of this, another plate can be stacked. This is repeated until all seven disks are stacked. The motor (NEMA17 42mm stepper motor) can be screwed into the motor stand in the base using thread-cutting screws (410 stainless steel, #2, 0.25”; McM 94629A110). The shelves are supported by beams that fit into the base and are screwed in using hex nuts (18-8 stainless steel, 8-32; 91841A009) and bolts (18-8 stainless steel, hex head; McM 92314A196). The acrylic beams have cuts in them to support each shelf with adjacent holes for bolts. The shelves have similar holes that align at a 90° angle and are fixed together using steel corner brackets (zinc-plated, 7/8” x 7/8” x 5/8”; 1556A24). On the farthest side of the shelves from the stack of disks are holes for the camera holders. These lock into place, and each camera (ALPCAM 5-megapixel webcam, full HD 1944P, USB, wide angle 2.8-12 mm varifocal lens; B08CGXH9CC) is screwed into place (passivated, 18-8 stainless steel, pan head Phillips screw, 8-32 thread, 3/8” long; 91772A192). Supports for the backlights fit into the opposite side of the shelves. A detailed CAD model is shown in Figure 1.

#### 7.1.4 Electronics

All electronics are controlled locally using a Raspberry Pi 5. For this system, four main control systems exist: a stepper motor for rotation, MOSFET controlled backlights, cameras, and a hall sensor for calibration. The stepper motor is regulated by a L298N stepper motor driver module (AMZ B0CYCNFKQ5) and powered by a 3V-24V dialed AC/DC converter (AMZ B0CJM3C41J). The backlights (Adafruit 1621, 45 mm x 86 mm; AMZ B00R5CDIG4) are controlled using a MOSFET (IRLZ44N) and powered by a 3V AC/DC converter (AMZ B0CX8SRL76). The cameras are connected to the Raspberry Pi through an externally-powered 10-port USB hub (AMZ B0797NZFYP). The hall sensor (A3144; AMZ B0DQ4GV916) is controlled directly by the Raspberry Pi. Detailed electronics schematics are provided in Figure S13.

### 7.2 Control systems

All electronics are controlled locally by a Raspberry Pi 5 computer, which manages motor control, imaging, and data logging through a custom user interface. For motor control, the Raspberry Pi communicates with a motor driver to perform precise step sequences defined by the rotational calibration routine. Camera triggering and backlight activation are synchronized, ensuring each sample is imaged immediately after alignment. A user interface is used to define parameters during the run, such as rotational calibration frequency, sampling frequency, and length of run. An Excel spreadsheet is uploaded containing sample information and locations. All scripts for operating this device using the user interface are provided at the following link: https://github.com/olsenlabmit/Automated_Biodeg_Control_GUI.git.

#### 7.2.1 Rotational calibration

Rotational calibration is achieved using a Hall sensor (A3144) positioned adjacent to the stepper motor (Moons’ NEMA-17, 42 mm, 1.8° step angle, operated in 1/16 microstepping mode with a L298N driver). To calibrate, the number of steps for a full rotation is measured, and a variable stepping routine is implemented using the values of a calibration cycle to account for precise fractional stepping required to maintain alignment throughout a sampling period. This fractional-stepping strategy ensured reliable and consistent sample positioning (Figures S14-S16). Images can stay aligned for up to 622.4±49.3 samples using this method, which is significantly above a full rotation of 70 samples at maximum capacity.

#### 7.2.2 Imaging setup and intensity calibration

Each shelf holds a camera (1944P USB camera with wide-angle 2.8-12mm varifocal lens) aligned with the samples on a disk, along with a backlight (LED, 23 mm x 75 mm) that illuminates the samples on the disk below it. The backlight provides transmitted light through each cuvette, enhancing contrast and making suspended polymers more clearly visible. These backlights are controlled by the Raspberry Pi using a MOSFET (Figure S17). The brightness of each backlight is controlled by independent potentiometers (100 ohm-2M ohm variable resistor 6mm) and adjusted for uniform brightness among all levels (Figure S18). To account for small fluctuations in light intensity during a run, the exposure time for each camera is adjusted to a normalized light intensity when no sample is present. This calibration is automatically performed at the beginning of every sample period.

#### 7.2.3 System feedback

During a run, a few failsafe measures are taken to ensure the device performs properly. Using a high-throughput intensity profiling technique discussed in Section 3.1, the center of samples in images can be determined during an imaging rotation. If a center is identified to be towards the edge of an image, the number of steps for the next sample will be modified to ensure that the next sample is more centered, preventing downstream misalignment for that sampling period. To observe motor malfunctions and prevent instrument damage, the rotation will stop and reattempt calibration if the number of steps required to perform a full rotation exceeds an expected range. After three failed attempts, the motor will power off and return an error. Additional checks were added for unexpected power losses, disconnected drivers, and large fluctuations in backlight intensity.

### 7.3 Sample preparation

Clear-zone samples are prepared similar to the method described by Fransen and Av-Ron et al.^26^ Double concentrated media and agar are prepared. Prior to sample preparation, the agar solution is melted and placed in a water bath at 65 °C. 20 mL aliquots of double concentrated media are prepared, and one aliquot is added to the water bath. Once heated, 20 mL of double concentrated agar is added to the media aliquot. 20-200 mg of polymer is weighed and dissolved in 0.8-2 mL DCM. Once dissolved, the polymer/DCM mixture is added to 40 mL of media agar at 65 °C. The mixture is kept at elevated temperature for 30 seconds while the DCM is boiled-off. More time is allowed if bubbles persist. The mixture is homogenized for 30 seconds, allowed to sit for 15 seconds, and homogenized another 15 seconds. 0.8 mL of the mixture is pipetted into cuvettes and allowed to cool at room temperature. A lid is placed on each cuvette, and these samples are placed at 4 °C for no longer than one week. Concentrations of polymers vary depending on the turbidity of the polymer in the sample. 1 mg/mL is recommended for most polymers initially but can be significantly increased or decreased if needed. Polymer not soluble can still be compatible depending on the brittleness and strength of the material; fine powders can be added directly to the media agar without DCM. A no-polymer control is always used to determine if hydrolysis occurs.

### 7.4 Sample inoculation and loading

Prior to inoculation, microbial cultures are grown from freezer stock until stationary phase. 5-50 mL of media is inoculated 1:1000 (V_culture_:V_media_) with culture and grown until early-middle exponential phase which, depending on the species, can vary greatly. These cultures are then slightly diluted to a standardized OD_600_ of 0.8. If a consortium is being used, the cultures are mixed in a desired ratio. Additional steps, such as calculating CFU, can be used to further standardize this mixing step. The lid is removed from each sample, and 15 µL of culture is added. The top of each cuvette is covered with a small piece of parafilm, and the lid is pushed on top. The parafilm adds an additional seal to prevent evaporation for multiple weeks. The samples can be directly added to the device in the incubator by slightly lifting the plate above each level and sliding the cuvette into the holder.

### 7.5 Starting a run

Once the samples are added to the device, the user can prepare a spreadsheet with all sample information, including the location of the sample in the device (level and position), the name of the sample, and the corresponding no-species control for comparison. The template for this Excel spreadsheet is included in the GitHub repository. The user can run the interface script to open a GUI with multiple selection options and custom inputs. The user needs to first select the samples.xls file. The interface will automatically screen the spreadsheet for formatting errors and will alert the user with issues. The user needs to set a time between sampling periods. It is suggested to sample every 15 minutes for the most precise analysis; however, any quicker could lead to issues with the sampling periods overlapping with a fully-loaded device and calibration steps. Longer times between measurements are also possible, depending on the application, with the corresponding reduction in data density. The user also needs to select a length of run (either as time or number of samples), or if left blank, it will continue to sample until stopped by the user. Two more optional calibration inputs are remaining. One is for the frequency of rotational calibration, and the other is for the targeted intensity during light calibration (200 by default).

### 7.6 During a run

During a run on the device, the GUI will provide information on the performance of the device (Figure S19). An image of the previous picture taken will appear and update constantly. A graphical interpretation of a circular level with filled in dots representing samples shows the current position of the device during sampling. The length of the run completed is also provided. Calibration information, including the number of steps determined per rotation and the exposure required to hit the target intensity, is provided and updated. Combined, this provides the user with real-time feedback on the status of the run. Additionally, some operational checks are provided to alert the user of issues and to prevent damage to the device. If the hall sensor can no longer detect a magnet during rotation, suggesting that either the motor malfunctioned or the rotation is stuck, two more attempts will be made before terminating the run with a message to the user. Whenever the device is sampling or calibrating, the lights will be turned on, and the words “Lights On” will turn bright green. This will warn the user against opening the device during operation as well. As the run occurs, all images are saved to folders for each sampling period with the names of the images containing information regarding the sample and sample time. The run will stop once the time-limit or maximum number of samples is reached, if defined; otherwise, the user can click “Stop Run.”

### 7.7 Analysis workflow

Following a run, a guided GUI allows the user to input customizations and parameters for the analysis, while providing automatic sample analysis. The script and analysis pipeline are available at https://github.com/olsenlabmit/Automated_Biodeg_Analysis.git. This is performed over a series of steps. First, the user must select the folder with all of the raw images during sampling with the “samples.xls” file with no-species standard correlations and sample names.

#### 7.7.1 File reorganization

In order to organize the files in a more user-friendly and structurally-relevant way, an initial step copies all of the information from the raw data collection (sample period-based) into folders broken down by each sample (Figure S20). This makes later analyses much easier and quicker, by allowing for sample-based analysis and compiling information by sample rather than sampling period. Due to the large sample volumes, this step can vary from a few minutes to over an hour.

#### 7.7.2 Level cutoffs

When trimming the shading area in later steps, it is necessary to define a top and bottom pixel cutoff. Each level has slightly different camera alignments, so this must be defined only once per level, as long as the camera is not changed. A tab on the analysis interface lets the user define these cutoffs with image overlay (Figure S21). The image should be trimmed right below where the holder angles inward, to allow some space for colony discoloring and slight evaporation for longer periods, and right above where the backlight ends. The center of the image can also be defined here to use as an initial selection for the ML model if the intensity profile method is not desired, even as a method to detect the initial selection. These values can be adjusted as desired by the user. Input boxes allow the user to define these cutoffs with updated overlays showing where they will be applied.

#### 7.7.3 Shade generation analysis

Using the methods of intensity profiling and the machine learning approach discussed in Section 3.1, the center of every sample is determined. In the interface, the user has many options to define (Figure S22). If running the ML model, the user can select between using CPU or GPU with the GPU showing significantly faster analysis when using the SAM model (∼1.5 seconds versus ∼35 seconds). The SAM-Base model and SAM-Huge model can be selected with a strong recommendation to use the SAM-Huge model, as the base model has some issues with correctly identifying the sample. If using a CPU, it is encouraged to select “Enable CPU quantization,” as this will greatly decrease the time required to run the model on a CPU. The user can also throttle the method with delays and cooldown periods, if overheating is a concern. If only the intensity-profile method is desired (most cases), running only this method can be selected. There is also an option to use the intensity profile as an initial selection for the ML approach if desired; otherwise, the center of the image will be pulled from the level cutoff step. A subsampling process can also be used to avoid analyzing the entire image set. The user can select a range of images, a percentage of images, or a total number of equal distributed images to encapsulate a representative set. Depending on the level of detail needed and the target visualization, as low as ∼50-75 images can be sufficient in some cases, but hundreds to thousands are recommended whenever possible. The user can also select the option to overwrite existing shades or just ignore previously analyzed images. Real-time images will be shown in the GUI throughout the analysis with the identified center marked with overlay as well as a progress bar. Images of this interface can be found in Figure S22.

#### 7.7.5 Individual plot generation

A plotting step allows the user to generate plots that are purely sample independent and does not rely on a separate no-species control. These plots include shading curves, a degradation heatmap, and segmented (depth-fixed) bar plots. Once plotted, the user can also perform an interactive curve review to remove curves that may be erroneous due to unforeseen operational issues. Time-lapse videos can also be generated. These videos will use the center information from the analysis step to align each frame to the same “center” creating smooth time-lapse videos of degradation with a level of detail previously unattainable. These videos can also be customized with a wide array of display options. All of these can be created by a simple button on the GUI with customization options available, making visualization easy (Figure S23).

#### 7.7.6 Statistical and fitting analysis

Plots and analyses that require comparison (such as to a no-species control) can also be performed in an automatic process with customization options (Figure S24). These plots include the net degradation curves that use the difference between areas in individual sample and control shades over time, various fits (including a modified Gompertz fit), and a steepest slope comparison plot showing the derivative of the fitting Gompertz curve.

In this step, the area under the shading curve for a sample is reduced by the area under the control defined in the samples.xls Excel file at every time point. These values can be plotted over time to generate a “net degradation” curve. These curves keep track of the deviation of a sample from the control, encapsulating degradation. This fit is applied using scipy’s *curve_fit* function with defined bounds to ensure convergence, including fallback strategies with relaxed bounds and data normalization if the initial fit fails. This function uses the R-squared values to asses fit quality and extracts key parameters. Additionally, to aid in visualization and experimental debugging, a time-lapse plotting video can be easily generated, showing the individual shading curves for both the sample and the control, the difference between these, and the net degradation curve being generated over time (Figure 7). A time-lapse image at each corresponding time-point is shown as well.

To identify whether or not samples displayed significant degradation, a dual-criteria approach that combines two statistical tests is used: CDI-based significance and Gompertz *µ* parameter significance. The classification begins with calculating two CDI values: the standardized CDI value (an integration of the net degradation curve) and the Onset-Adjusted CDI (the CDI value found with a horizontal shift to align onset λ times). Both CDI values are calculated using trapezoidal integration of the net degradation data (difference between sample and control). For statistical sample testing, the pipeline performs one-sample t-tests comparing the CDI values against zero, requiring at least 2 replicates per group. A sample is classified as biodegrading if either the Onset CDI t-test is significant (*p* less than a user-defined cutoff, typically 0.05) or the Gompertz *µ* parameter t-test is significant, assuming an accurate model fit (typically R^2^ > 0.99). All p-values and fit criteria are provided as an output.

#### 7.7.7 Group comparisons

To make comparisons easier, a comparison among groups feature was added to the GUI (Figure S25). This feature allows the user to submit groups of samples, with labels, to perform statistical analyses among them. Additionally, comparison plots among groups are also generated, including bar plots comparing rate, the raw shading curves, and comparisons among other fit parameters.

### 7.8 Gel permeation chromatography (GPC) analysis for polymer molecular weights

The molecular weights of the polymers were determined using a 1260 HPLC (Agilent Technologies) with a 4.6 mm PL HFIP gel column, which ranges from 200 Da to 2 million Da and was maintained at 35 °C. The mobile phase was HFIP with potassium trifluoroacetate (KTFA) [0.05 M KTFA in HFIP], and the flow rate of the mobile phase was 0.3 mL/min. A calibration curve was made using narrow-dispersity poly(methyl methacrylate) standards. The polymer solutions were prepared by dissolving samples in HFIP at ∼2.0 mg/mL at ∼20 °C.

### 7.9 Reproducibility test

This test was performed using independent samples and followed the sample preparation procedure in Section 6.2. Each sample was made from 2 mg/mL samples of poly(1,4-butylene adipate) (P14BA) prepared on separate days, and cultures of *Pseudomonas stutzeri* were inoculated from freezer stock in Pseudomonas Medium (Table S4) on separate days. Each sample was inoculated separately and placed in the device at different positions. F-statistics (ANOVA) were calculated using one-way ANOVA through scipy’s *stat.f_oneway()* function. This method compares the variance between different batches against the variance within batches, where the F-statistic represents the ratio of between-group variance to within-group variance. This requires at least two batches with valid data and tests the null hypothesis that all batch means are equal. A significant F-statistic (p < 0.05) indicates a significant difference between batches. The coefficient of variation (CV%) is calculated using the standard formula (standard deviation divided by mean, multiplied by 100).

### 7.10 Consortia study

The consortia study was performed using five bacteria (*Pseudomonas stutzeri, Paucimonas lemoignei, Rhodococcus ruber, Acidovorax facilis,* and *Bacillus subtilis*) and seven polymers (P14BA, P3HB, PCL, PBAT, PEGS, PBS, and PET). For this multi-species biodegradation study, five species were selected based on evidence of extracellular degradation. *P. stutzeri* is a gram-negative facultative anaerobe commonly isolated in soil, marine sediments, and wastewater and is reported to degrade a diverse set of PHAs.^38–41^ *P. lemoignei* is an aerobic gram-negative bacterium with a highly-diverse known set of expressed extracellular depolymerases.^42–45^ This organism is a model organism for biodegradation studies for its ability to degrade a wide range of structures.^26,46,47^ *R. ruber*, a gram-positive organism, has shown limited evidence of breaking-down difficult to degrade polymers, such as PE and polyurethane in ideal conditions.^48–51^ *A. facilis* is a known producer of PhaZ-type enzymes that hydrolyze PHB and PHBV films.^52,53^ *B. subtilis* is a gram-positive organism, widely distributed in soil and plant rhizospheres, and is a model organism for secretion and enzyme engineering, producing a wide range of proteases.^54–57^ Seed cultures were grown in rich medium prior to the assay: *P. stutzeri* and *R. ruber* in NB, *A. facilis* in LB, and *P. lemoignei* in Pseudomonas medium. For the biodegradation assay, each sample was then prepared as detailed in Section 6.2 at 80 mg/mL in MSM2 medium — a carbon-limited minimal medium in which the test polymer serves as the primary carbon source (Table S4).^27^ Cultures were mixed in a 1:1:1 ratio to form consortia. Images were captured every 30 minutes for two weeks, with rotational calibration every five periods.

## References

(1) Dokl, M.; Copot, A.; Krajnc, D.; Fan, Y. Van; Vujanović, A.; Aviso, K. B.; Tan, R. R.; Kravanja, Z.; Čuček, L. Global Projections of Plastic Use, End-of-Life Fate and Potential Changes in Consumption, Reduction, Recycling and Replacement with Bioplastics to 2050. Sustain. Prod. Consum. 2024, *51*, 498–518. 10.1016/J.SPC.2024.09.025.

2. Reducing Plastic Production to Achieve Climate Goals (Center for International Environmental Law; CIEL).

(3) Geyer, R.; Jambeck, J. R.; Law, K. L. Production, Use, and Fate of All Plastics Ever Made. Sci. Adv. 2017, 3 (7), e1700782. 10.1126/SCIADV.1700782.

(4) Kibria, M. G.; Masuk, N. I.; Safayet, R.; Nguyen, H. Q.; Mourshed, M. Plastic Waste: Challenges and Opportunities to Mitigate Pollution and Effective Management. Int. J. Environ. Res. 2023, 17 (1), 20. 10.1007/S41742-023-00507-Z.

(5) Samir, A.; Ashour, F. H.; Hakim, A. A. A.; Bassyouni, M. Recent Advances in Biodegradable Polymers for Sustainable Applications. Npj Mater. Degrad. 2022, 6 (1), 1–28. 10.1038/S41529-022-00277-7;SUBJMETA.

(6) Joseph, E.; Tohidifar, P.; Sarver, C. T.; Mackie, R. I.; Rao, C. V. Fundamentals of Polymer Biodegradation Mechanisms. Biodegradable Polymers in the Circular Plastics Economy 2022, 17–58. 10.1002/9783527827589.CH2.

(7) Silva, R. R. A.; Marques, C. S.; Arruda, T. R.; Teixeira, S. C.; de Oliveira, T. V. Biodegradation of Polymers: Stages, Measurement, Standards and Prospects. Macromol 2023, Vol. 3, Pages 371-399 2023, 3 (2), 371–399. 10.3390/MACROMOL3020023.

(8) Albright, V. C.; Chai, Y. Knowledge Gaps in Polymer Biodegradation Research. Environ. Sci. Technol. 2021, 55 (17), 11476–11488. 10.1021/ACS.EST.1C00994.

(9) Lucas, N.; Bienaime, C.; Belloy, C.; Queneudec, M.; Silvestre, F.; Nava-Saucedo, J. E. Polymer Biodegradation: Mechanisms and Estimation Techniques – A Review. Chemosphere 2008, 73 (4), 429–442. 10.1016/J.CHEMOSPHERE.2008.06.064.

(10) Cai, Z.; Li, M.; Zhu, Z.; Wang, X.; Huang, Y.; Li, T.; Gong, H.; Yan, M. Biological Degradation of Plastics and Microplastics: A Recent Perspective on Associated Mechanisms and Influencing Factors. Microorganisms 2023, 11 (7), 1661. 10.3390/MICROORGANISMS11071661.

(11) Folino, A.; Pangallo, D.; Calabrò, P. S. Assessing Bioplastics Biodegradability by Standard and Research Methods: Current Trends and Open Issues. J. Environ. Chem. Eng. 2023, 11 (2), 109424. 10.1016/J.JECE.2023.109424.

(12) Yu, Y.; Flury, M. Unlocking the Potentials of Biodegradable Plastics with Proper Management and Evaluation at Environmentally Relevant Concentrations. npj Materials Sustainability 2024 2:1 2024, 2 (1), 1–7. 10.1038/S44296-024-00012-0.

(13) Afshar, V.; Boldrin, S. ; Astrup, A. ; Daugaard, T. F.; Hartmann, A. E. General Rights Degradation of Biodegradable Plastics in Waste Management Systems and the Open Environment: A Critical Review. J. Clean. Prod. 2024, 434, 140000. 10.1016/j.jclepro.2023.140000.

(14) Ghosh, K.; Jones, B. H. Roadmap to Biodegradable Plastics—Current State and Research Needs. ACS Sustain. Chem. Eng. 2021, 9 (18), 6170–6187. 10.1021/ACSSUSCHEMENG.1C00801.

(15) Folino, A.; Pangallo, D.; Calabrò, P. S. Assessing Bioplastics Biodegradability by Standard and Research Methods: Current Trends and Open Issues. J. Environ. Chem. Eng. 2023, 11 (2), 109424. 10.1016/J.JECE.2023.109424.

(16) Singh, N.; Lane, S.; Yu, T.; Lu, J.; Ramos, A.; Cui, H.; Zhao, H. A Generalized Platform for Artificial Intelligence-Powered Autonomous Enzyme Engineering. Nature Communications 2025, 16 (1), 1–13. 10.1038/S41467-025-61209-Y;TECHMETA.

(17) Landwehr, G. M.; Bogart, J. W.; Magalhaes, C.; Hammarlund, E. G.; Karim, A. S.; Jewett, M. C. Accelerated Enzyme Engineering by Machine-Learning Guided Cell-Free Expression. Nature Communications 2025, 16 (1), 1–13. 10.1038/S41467-024-55399-0;TECHMETA.

(18) Yang, J.; Li, F. Z.; Arnold, F. H. Opportunities and Challenges for Machine Learning-Assisted Enzyme Engineering. ACS Cent. Sci. 2024, 10 (2), 226–241. 10.1021/ACSCENTSCI.3C01275.

(19) Pires, J. R. A.; Souza, V. G. L.; Fuciños, P.; Pastrana, L.; Fernando, A. L. Methodologies to Assess the Biodegradability of Bio-Based Polymers—Current Knowledge and Existing Gaps. Polymers (Basel). 2022, 14 (7), 1359. 10.3390/POLYM14071359.

20. ISO 14855, Determination of the ultimate aerobic biodegradability of plastic materials under controlled composting conditions — Method by analysis of evolved carbon dioxide. https://www.iso.org/obp/ui/?utm_source=chatgpt.com#iso:std:iso:14855:-2:ed-2:v1:en (accessed 2025-10-14).

21. Test Method for Determining Aerobic Biodegradation of Plastic Materials Under Controlled Composting Conditions, Incorporating Thermophilic Temperatures. 2021. 10.1520/D5338-15R21.

(22) Cai, Z.; Li, M.; Zhu, Z.; Wang, X.; Huang, Y.; Li, T.; Gong, H.; Yan, M. Biological Degradation of Plastics and Microplastics: A Recent Perspective on Associated Mechanisms and Influencing Factors. Microorganisms 2023, 11 (7), 1661. 10.3390/MICROORGANISMS11071661.

(23) Scott, J.; Golyshin, P. N.; Holland, S. I.; Pereira, R.; Ngo, H. T. T.; Kaiser, M.; Gutierrez, T. Systematic Critical Review of Studies and Methods Assessing Microbial Degradation of Plastics in the Marine Environment: Evidence Base and Recommendations. Science of The Total Environment 2025, 999, 180277. 10.1016/J.SCITOTENV.2025.180277.

(24) Augusta, J.; Müller, R. J.; Widdecke, H. A Rapid Evaluation Plate-Test for the Biodegradability of Plastics. Appl. Microbiol. Biotechnol. 1993, 39 (4–5), 673–678. 10.1007/BF00205073/METRICS.

(25) Viljakainen, V. R.; Hug, L. A. New Approaches for the Characterization of Plastic-Associated Microbial Communities and the Discovery of Plastic-Degrading Microorganisms and Enzymes. Comput. Struct. Biotechnol. J. 2021, 19, 6191. 10.1016/J.CSBJ.2021.11.023.

(26) Fransen, K. A.; Av-Ron, S. H. M.; Buchanan, T. R.; Walsh, D. J.; Rota, D. T.; Van Note, L.; Olsen, B. D. High-Throughput Experimentation for Discovery of Biodegradable Polyesters. Proc. Natl. Acad. Sci. U. S. A. 2023, 120 (23), e2220021120. 10.1073/PNAS.2220021120/SUPPL_FILE/PNAS.2220021120.SD03.CSV.

27. Zappi, A.; Casey, J.; Fransen, K.; Godbille-Cardona, G.; Mamrol, N.; Prather, K. L. J.; Olsen, B. D. High-Throughput Fingerprinting of Polymer Biodegradation across Phylogenetically Diverse Microorganisms. *(submitted)*.

(28) Kirillov, A.; Mintun, E.; Ravi, N.; Mao, H.; Rolland, C.; Gustafson, L.; Xiao, T.; Whitehead, S.; Berg, A. C.; Lo, W.-Y.; Dollár, P.; Girshick, R. Segment Anything.

29. BioRender: Scientific Figure and Illustration Software. https://www.biorender.com (accessed 2026-04-25).

(30) Av-Ron, S. H. M.; Mamrol, N. D.; Walsh, D. J.; Fransen, K. A.; Olsen, B. D. High-Throughput Measurement of Biodegradation Rates Using the Clear-Zone Assay. ACS Measurement Science Au 2026. 10.1021/ACSMEASURESCIAU.6C00059.

(31) Fransen, K. A.; Av-Ron, S. H. M.; Buchanan, T. R.; Walsh, D. J.; Rota, D. T.; Van Note, L.; Olsen, B. D. High-Throughput Experimentation for Discovery of Biodegradable Polyesters. Proc. Natl. Acad. Sci. U. S. A. 2023, 120 (23), e2220021120. 10.1073/PNAS.2220021120/SUPPL_FILE/PNAS.2220021120.SD04.PDF.

(32) Benjamin Gompertz. On the Nature of the Function Expressive of the Law of Human Mortality, and on a New Mode of Determining the Value of Life Contingencies. In a Letter to Francis Baily, Esq. F. R. S. &c. Philos. Trans. R. Soc. Lond. 1825, 115, 513–583. 10.1098/RSTL.1825.0026.

(33) Tjørve, K. M. C.; Tjørve, E. The Use of Gompertz Models in Growth Analyses, and New Gompertz-Model Approach: An Addition to the Unified-Richards Family. PLoS One 2017, 12 (6), e0178691. 10.1371/JOURNAL.PONE.0178691.

(34) Salinas, J.; Martínez-Gallardo, M. R.; Jurado, M. M.; Suárez-Estrella, F.; López-González, J. A.; Estrella-González, M. J.; Toribio, A. J.; Carpena-Istán, V.; Barbani, N.; Cappello, M.; Cinelli, P.; López, M. J. Microbial Consortia for Multi-Plastic Waste Biodegradation: Selection and Validation. *Environ*. Technol. Innov. 2024, 36, 103887. 10.1016/J.ETI.2024.103887.

(35) Cao, Z.; Yan, W.; Ding, M.; Yuan, Y. Construction of Microbial Consortia for Microbial Degradation of Complex Compounds. Front. Bioeng. Biotechnol. 2022, 10. 10.3389/FBIOE.2022.1051233.

(36) Salinas, J.; Carpena, V.; Martínez-Gallardo, M. R.; Segado, M.; Estrella-González, M. J.; Toribio, A. J.; Jurado, M. M.; López-González, J. A.; Suárez-Estrella, F.; López, M. J. Development of Plastic-Degrading Microbial Consortia by Induced Selection in Microcosms. Front. Microbiol. 2023, 14, 1143769. 10.3389/FMICB.2023.1143769/BIBTEX.

(37) Bhatia, S. K.; Bhatia, R. K.; Choi, Y. K.; Kan, E.; Kim, Y. G.; Yang, Y. H. Biotechnological Potential of Microbial Consortia and Future Perspectives. Crit. Rev. Biotechnol. 2018, 38 (8), 1209–1229. 10.1080/07388551.2018.1471445.

(38) Inoue, M.; Hirose, Y.; Tobe, R.; Saito, S.; Aono, R.; Prakash, N. T.; Mihara, H. Complete Genome Sequence of Pseudomonas Stutzeri Strain F2a, Isolated from Seleniferous Soil. Microbiol. Resour. Announc. 2021, 10 (33), e00631–21. 10.1128/MRA.00631-21.

(39) Suzuki, M.; Tachibana, Y.; Kasuya, K. ichi. Biodegradability of Poly(3-Hydroxyalkanoate) and Poly(ε-Caprolactone) via Biological Carbon Cycles in Marine Environments. Polym. J. 2021, 53 (1), 47–66. 10.1038/S41428-020-00396-5;SUBJMETA.

(40) Mukai, K.; Yamada, K.; Doi, Y. Efficient Hydrolysis of Polyhydroxyalkanoates by Pseudomonas Stutzeri YM1414 Isolated from Lake Water. Polym. Degrad. Stab. 1994, 43 (3), 319–327. 10.1016/0141-3910(94)90002-7.

(41) Sommer, M.; Xie, H.; Michel, H. Pseudomonas Stutzeri as an Alternative Host for Membrane Proteins. Microb. Cell Fact. 2017, 16 (1), 1–16. 10.1186/S12934-017-0771-0/FIGURES/5.

(42) Handrick, R.; Reinhardt, S.; Focarete, M. L.; Scandola, M.; Adamus, G.; Kowalczuk, M.; Jendrossek, D. A New Type of Thermoalkalophilic Hydrolase of Paucimonas Lemoignei with High Specificity for Amorphous Polyesters of Short Chain-Length Hydroxyalkanoic Acids. Journal of Biological Chemistry 2001, 276 (39), 36215–36224. 10.1074/jbc.M101106200.

(43) Nakayama, K.; Saito, T.; Fukui, T.; Shirakura, Y.; Tomita, K. Purification and Properties of Extracellular Poly(3-Hydroxybutyrate) Depolymerases from Pseudomonas Lemoignei. Biochimica et Biophysica Acta (BBA) -Protein Structure and Molecular Enzymology 1985, 827 (1), 63–72. 10.1016/0167-4838(85)90101-3.

(44) Schöber, U.; Thiel, C.; Jendrossek, D. Poly(3-Hydroxyvalerate) Depolymerase of Pseudomonas Lemoignei. Appl. Environ. Microbiol. 2000, 66 (4), 1385. 10.1128/AEM.66.4.1385-1392.2000.

(45) Jendrossek, D.; Frisse, A.; Behrends, A.; Andermann, M.; Kratzin, H. D.; Stanislawski, T.; Schlegel, H. G.; Jendrossek, D.; Müller, B.; Schlegel, H. G.; Biochem, E. J. Biochemical and Molecular Characterization of the Pseudomonas Lemoignei Polyhydroxyalkanoate Depolymerase System. J. Bacteriol. 1995, 177 (3), 596–607.

(46) Paloyan, A.; Tadevosyan, M.; Ghevondyan, D.; Khoyetsyan, L.; Karapetyan, M.; Margaryan, A.; Antranikian, G.; Panosyan, H. Biodegradation of Polyhydroxyalkanoates: Current State and Future Prospects. Front. Microbiol. 2025, 16, 1542468. 10.3389/FMICB.2025.1542468/FULL.

(47) Bhatt, R.; Patel, K.; Trivedi, U. Biodegradation of Poly (3-Hydroxyalkanoates). 2011. 10.1039/BK9781849731515-00311.

(48) Sivan, A.; Szanto, M.; Pavlov, V. Biofilm Development of the Polyethylene-Degrading Bacterium Rhodococcus Ruber. Appl. Microbiol. Biotechnol. 2006, 72 (2), 346–352. 10.1007/S00253-005-0259-4.

(49) Goudriaan, M.; Morales, V. H.; van der Meer, M. T. J.; Mets, A.; Ndhlovu, R. T.; van Heerwaarden, J.; Simon, S.; Heuer, V. B.; Hinrichs, K. U.; Niemann, H. A Stable Isotope Assay with 13C-Labeled Polyethylene to Investigate Plastic Mineralization Mediated by Rhodococcus Ruber. Mar. Pollut. Bull. 2023, 186. 10.1016/j.marpolbul.2022.114369.

(50) Bergeson, A. R.; Silvera, A. J.; Alper, H. S. Bottlenecks in Biobased Approaches to Plastic Degradation. Nat. Commun. 2024, 15 (1), 1–9. 10.1038/S41467-024-49146-8;SUBJMETA.

(51) Zampolli, J.; Orro, A.; Vezzini, D.; Di Gennaro, P. Genome-Based Exploration of Rhodococcus Species for Plastic-Degrading Genetic Determinants Using Bioinformatic Analysis. Microorganisms 2022, 10 (9), 1846. 10.3390/MICROORGANISMS10091846/S1.

(52) Nojiri, M.; Saito, T. Structure and Function of Poly(3-Hydroxybutyrate) Depolymerase from Alcaligenes Faecalis T1. J. Bacteriol. 1997, 179 (22), 6965. 10.1128/JB.179.22.6965-6970.1997.

(53) Kita, K.; Mashiba, S. I.; Nagita, M.; Ishimaru, K.; Okamoto, K.; Yanase, H.; Kato, N. Cloning of Poly(3-Hydroxybutyrate) Depolymerase from a Marine Bacterium, Alcaligenes Faecalis AE122, and Characterization of Its Gene Product. Biochimica et Biophysica Acta (BBA) -Gene Structure and Expression 1997, 1352 (1), 113–122. 10.1016/S0167-4781(97)00011-0.

(54) van Dijl, J. M.; Hecker, M. Bacillus Subtilis: From Soil Bacterium to Super-Secreting Cell Factory. Microb. Cell Fact. 2013, 12 (1), 3. 10.1186/1475-2859-12-3.

(55) Rosazza, T.; Eigentler, L.; Earl, C.; Davidson, F. A.; Stanley-Wall, N. R. Bacillus Subtilis Extracellular Protease Production Incurs a Context-dependent Cost. Mol. Microbiol. 2023, 120 (2), 105. 10.1111/MMI.15110.

(56) Rowe, L.; Howard, G. T. Growth of Bacillus Subtilis on Polyurethane and the Purification and Characterization of a Polyurethanase-Lipase Enzyme. Int. Biodeterior. Biodegradation 2002, 50 (1), 33–40. 10.1016/S0964-8305(02)00047-1.

(57) Hermanová, S.; Bálková, R.; Voběrková, S.; Chamradová, I.; Omelková, J.; Richtera, L.; Mravcová, L.; Jančár, J. Biodegradation Study on Poly(ε-Caprolactone) with Bimodal Molecular Weight Distribution. J. Appl. Polym. Sci. 2013, 127 (6), 4726–4735. 10.1002/APP.38078.

