## Supporting Information for "Automated High-Throughput Biodegradation Testing Device"

### **Supporting Information for**
### Automated High-Throughput Biodegradation Testing Device


Alex Zappi[1], Sejal Gupta[2], Jignesh S. Mahajan[1], Gabriel da Silva Sousa[3], Eduardo Marinho Batalha[3], Solane Hilloury Oliveira da Silva[3], Nadia Sofia Oliveira Cunha[3], Adriana da Silva Nunes[3], Ademir Castro e Silva[3], Kristala L. J. Prather[1,*], Bradley D. Olsen[1,*]

[1]Department of Chemical Engineering, Massachusetts Institute of Technology, Cambridge, MA 02139, USA
[2]Department of Electrical Engineering and Computer Science, Massachusetts Institute of Technology, Cambridge, MA 02139, USA
[3]Centro de Estudos Superiores de Parintins (CESP), Universidade do Estado do Amazonas (UEA), Parintins, AM 69152-470, Brazil

*Corresponding authors: Bradley Olsen, Kristala L. J. Prather
Emails: bdolsen@mit.edu; kljp@mit.edu



1. CAD visualization of key electronic components (pg. S2)
2. Center-detection methods (pg. S3)
3. Comparison of center-detection processing times (pg. S4)
4. Trimming shade effects (pg. S5)
5. Quantified trimming effects (pg. S6)
6. Reproducibility among batches (pg. S7)
7. Rate extraction comparisons (pg. S9)
8. Molecular weights of polymers used in this study (pg. S10)
9. Materials for device construction (pg. S18)
10. Electronics schematics (pg. S19)
11. Rotational calibration method comparisons (pg. S20)
12. Resistance effects on sample intensity (pg. S23)
13. Operating GUI (pg. S24)
14. Analysis GUI Screenshots (pg. S25)
15. Growth media compositions (pg. S28)

### S1: CAD visualization of key electronic components

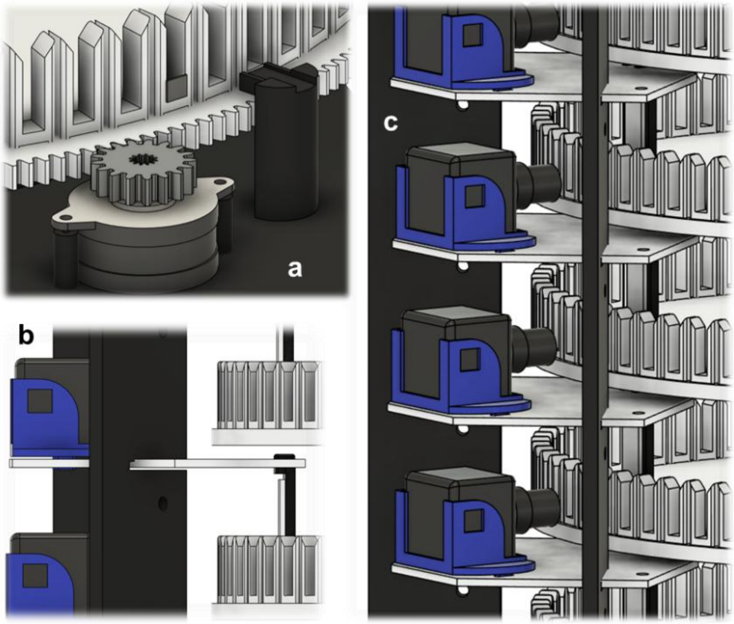


Figure S1: Close up CAD model of key electronic components. (a) NEMA-14 stepper motor with stand for hall sensor (A3144) and corresponding magnet attached to one of the sample holders. (b) Side-view of shelf with camera on top of shelf and light-source supported below it. (c) Shelves next to stack of disks.

#### S2: Center-Detection Methods

##### *Intensity Profile Method*

For each image, a 5-pixel wide horizontal slice of intensities in the center is used to develop an intensity profile (Figure 2c). These plots have a universal, characteristic profile with two bright peaks (an artifact of the clear plastic sides of the spectrophotometer cuvette) surrounding each sample area. Using SciPy’s “find_peaks” function with adaptive thresholds, these peaks are identified. If more than one peak is identified in unusually off-centered samples where the edge of an adjacent sample is present, the brightness between each peak-pairing is determined, and the highest average intensity between peaks is recognized as the sample as opposed to the opaque sample supports between tubes (Figure 2f). The middle of the peaks is identified as the center (Figure 2d). A user-defined thickness and vertical cutoffs chosen for each level in the UI define a rectangular area of integration for each image covering the region of interest. The optimal thickness of this center was found to be ~60 pixels which balances decreased noise with undesired parts of the image being excluded (noise quantification and edge effects are shown in Figures S3 and S4).

##### *Machine Learning Integrated Method*

Additionally, image segmentation can be applied to identify the cuvette center (Figure 2e). This method is mainly useful for centering images to generate time-lapse videos visualizing the degradation. This method uses the SAM-Huge model.[27] The only requirement is an initial selection of where the object may be which, in this case, is the center found by the intensity profile method. To find a new depth-dependent center, the average of each edge of the identified shade is used which can account for slight angles in the sample tube with a defined thickness. This shade is trimmed using vertical cutoffs and pixel thicknesses defined by the user.

### S3: Comparison of center-detection processing times

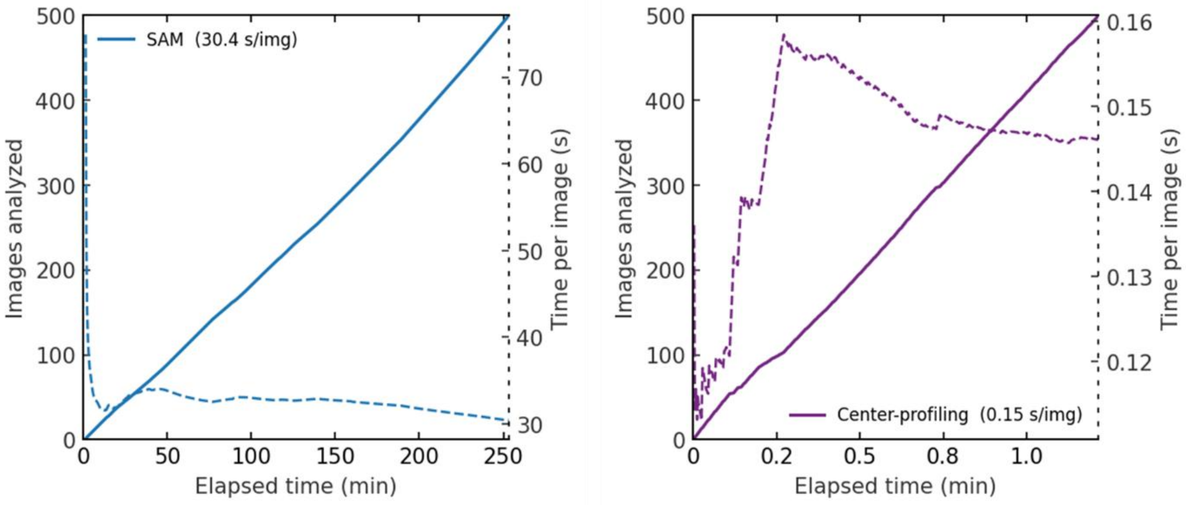


Figure S2: A comparison of processing time between the machine learning (SAM) model (left) and the center-detection method using intensity profiling (right) both using a CPU ($11^{th}$ Gen Intel® Core™ i7-1185G7).

#### S4: Trimming shade effects

In order to focus the shade on the region of interest and avoid including the back corners of the cuvette which would erroneously affect the shading curves, the identified region needs to be trimmed from the sides. Different thicknesses of this region were tested, and little differences in noise were observed between 15-25 pixels (Figure S4).

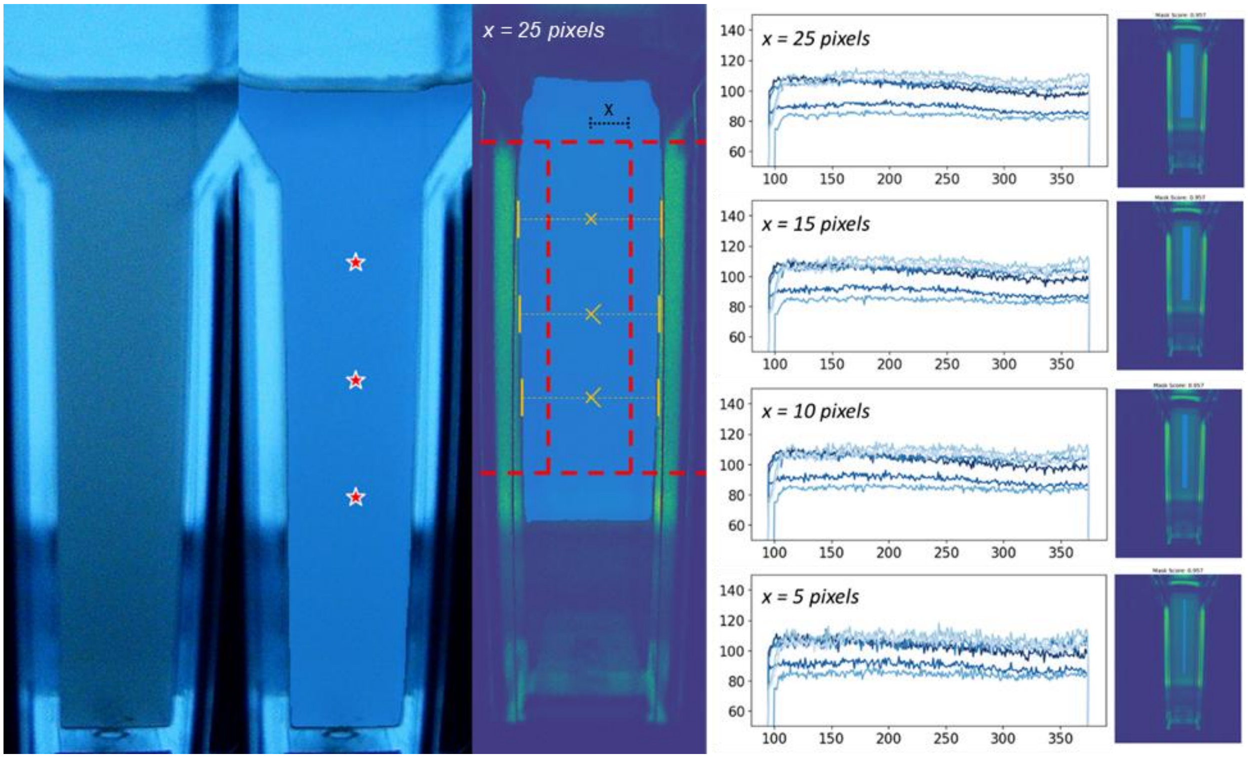


Figure S3: Trimming effects on shading curve noise. By decreasing the thickness of the region of interest, the horizontal average becomes more sensitive to slight differences in pixel intensities, increasing noise.

#### S5: Quantified trimming effects

Less than 15 pixels in width is when the noise is greatly amplified. It is recommended to operate the analysis at a thickness of 25 or greater to allow for more pixels to average across horizontally. Most analyses in this work, including the reproducibility and consortia studies, used a thickness of 60 pixels. Trimming too wide (>80 pixels) causes the gaps in between the samples to be included.

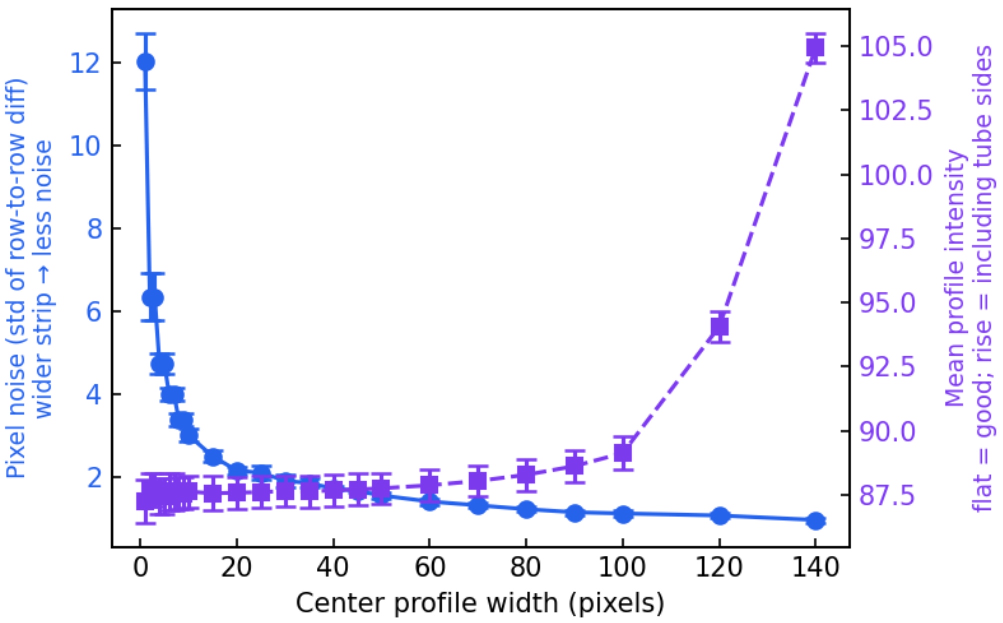


Figure S4: Effect of trimming on shading curve noise. The noise over three separate replicate samples were compared based on the thickness of trimming for shade generation (left axis). Additionally, the mean profile intensity was determined demonstrating the formation of edge effects at larger thicknesses (right).

#### S6: Reproducibility among batches

In order to further verify the reproducibility of these tests among independent batches, three sets of seven samples (P14BA in MSM2 media) were prepared on separate days using separate inocula of the same species (*P. stutzeri*). These samples were imaged every 15 minutes for 2 weeks on separate levels. Using the method previously described, key parameters were extracted, and all values for each sample are shown in Table S1. Steepest rate is the $\mu$ parameter from a Gompertz fit and shows consistent results among replicate batches (CV(%)=10.5%, $F$-statistic=0.60, $p$-value=0.56). Raw CDI, however, varied significantly among batches and even within the same batch (CV(%) = 36.41%, F-statisitc=13.50, $p < 0.01$). This variability is most likely an effect of minor fluctuations in the amount of media added to each sample cuvette, causing different onset time values. Replicates with earlier onset times showed higher CDI values. Aligning curves by lag time reduced CDI variability (Offset CDI CV = 20.91%) and reduced the between-batch variance relative to within-batch variance (F-statistic = 1.92), eliminating a detectable batch effect (p = 0.175) with improved reproducibility.

Table S1: Raw data from the reproducibility test. Sample names are defined as [polymer]_[batch]_[replicate #]. Standardized CDI is the raw area under the net degradation curve. Offset CDI is the area under the onset-shifted net degradation curve. Gompertz_A is the “A” parameter (maximum value). Gompertz_mu is the $\mu$ parameter (steepest slope). Gompertz_lambda is the “$\lambda$” parameter (onset time). Gompertz_C is the “C” parameter (vertical shift). The quality score is the $R^2$ value for the Gompertz fit.

| # | Sample | Standardized CDI | Offset CDI | gompertz_A | gompertz_mu | gompertz_lambda | gompertz_C | steepest_quality_score |
|---|---|---|---|---|---|---|---|---|
| 2_S | P14BA_T1_1 | 476.7907397 | 801.2236601 | 30.93296642 | 0.365338864 | 123.1251978 | -2.65971903 | 0.972072447 |
| 3_S | P14BA_T1_2 | 1236.106156 | 880.7269518 | 37.78517399 | 0.391904422 | 102.6278967 | -2.360122607 | 0.988565643 |
| 6_S | P14BA_T2_1 | 2885.103814 | 1143.761827 | 53.88233336 | 0.410106543 | 79.36173733 | -0.136265376 | 0.99857936 |
| 7_S | P14BA_T2_2 | 1920.937581 | 910.1084204 | 36.69897275 | 0.363782633 | 87.45954233 | -1.079042126 | 0.99607066 |
| 10_S | P14BA_T3_1 | 1890.201311 | 944.5578702 | 40.26056008 | 0.397908202 | 75.67988679 | -1.857918454 | 0.997550177 |
| 11_S | P14BA_T3_2 | 1616.77428 | 1065.304679 | 36.08507405 | 0.41552668 | 90.53246685 | -0.654559788 | 0.995976795 |
| 15_S | P14BA_T1_1 | 825.1073594 | 820.83838 | 40.02798872 | 0.387198928 | 109.7426445 | -3.392098478 | 0.976173077 |
| 16_S | P14BA_T1_2 | 877.1675129 | 752.5564876 | 39.18251229 | 0.388580555 | 101.9262568 | -4.306218254 | 0.984077816 |
| 19_S | P14BA_T2_1 | 2470.69033 | 1190.503418 | 97.13625059 | 0.435292526 | 90.3627755 | -1.359536457 | 0.979120227 |
| 20_S | P14BA_T2_2 | 1991.039144 | 541.2871773 | 42.72677978 | 0.322465971 | 47.95561106 | -4.930247689 | 0.97201615 |
| 23_S | P14BA_T3_1 | 1770.200692 | 1038.903764 | 48.9810426 | 0.393848535 | 85.26361026 | -1.142866822 | 0.99361249 |
| 24_S | P14BA_T3_2 | 2357.621307 | 1058.280144 | 48.70790756 | 0.398210361 | 78.31343191 | 0.744071011 | 0.994692153 |
| 28_S | P14BA_T1_1 | 790.0258867 | 789.6452971 | 35.98082677 | 0.359248783 | 110.6647537 | -3.007944067 | 0.989977317 |
| 29_S | P14BA_T1_2 | 748.8272835 | 787.6185643 | 34.04098532 | 0.398354304 | 108.0688748 | -4.029611377 | 0.990250506 |
| 32_S | P14BA_T2_1 | 1833.693186 | 815.8471815 | 39.41920139 | 0.344063469 | 86.25627638 | -1.556322218 | 0.996389716 |
| 33_S | P14BA_T2_2 | 1876.020783 | 848.4954932 | 46.16096161 | 0.363263366 | 84.28993329 | -2.61834795 | 0.997625857 |
| 36_S | P14BA_T3_1 | 1140.540472 | 1015.147623 | 40.18122011 | 0.383789666 | 107.5313866 | -0.434788469 | 0.998928755 |
| 37_S | P14BA_T3_2 | 275.2658339 | 128.7069395 | 0.680384191 | 1.848624013 | 16.37998764 | 0.851734695 | 0.641288889 |
| 41_S | P14BA_T1_1 | 319.5414176 | 570.9518468 | 28.221816 | 0.28812772 | 120.0876091 | -2.965215066 | 0.982499191 |
| 42_S | P14BA_T1_2 | 498.4448955 | 684.7544421 | 30.54623947 | 0.331677637 | 117.1967277 | -3.035658492 | 0.987504685 |
| 45_S | P14BA_T2_1 | 2254.020141 | 1130.173197 | 47.21888087 | 0.410734757 | 70.23631691 | -0.462369512 | 0.998927175 |
| 46_S | P14BA_T2_2 | 1497.988279 | 783.7354141 | 40.15841378 | 0.363302703 | 72.13390637 | -2.769453418 | 0.997340412 |
| 49_S | P14BA_T3_1 | 1259.0719 | 954.9019088 | 38.30769379 | 0.374785554 | 82.7838492 | -1.151813041 | 0.998103413 |
| 50_S | P14BA_T3_2 | 1533.922214 | 1042.522113 | 34.01271983 | 0.386731728 | 83.11833947 | 0.108934597 | 0.989241832 |
| 54_S | P14BA_T1_1 | 657.3890293 | 686.367373 | 33.96452178 | 0.343668362 | 108.3589107 | -3.697025651 | 0.989290664 |
| 55_S | P14BA_T1_2 | 12.20813386 | 509.1140252 | 28.84072821 | 0.336757098 | 124.2469275 | -5.018020813 | 0.965605685 |
| 58_S | P14BA_T2_1 | 1585.770713 | 761.4496938 | 37.51558684 | 0.33723351 | 88.67874597 | -2.124053233 | 0.997135318 |
| 59_S | P14BA_T2_2 | 2063.356338 | 833.1034324 | 42.56312802 | 0.347443173 | 79.82974927 | -1.826300166 | 0.998240228 |
| 62_S | P14BA_T3_1 | 1509.553083 | 935.3041616 | 47.81968277 | 0.373664607 | 83.81431741 | -1.942953608 | 0.997670578 |
| 63_S | P14BA_T3_2 | 1457.270471 | 910.5408348 | 39.58107542 | 0.368148283 | 88.02665647 | -1.282930264 | 0.998718425 |
| 67_S | P14BA_T1_1 | 485.5203149 | 799.3978887 | 52.81028584 | 0.350832622 | 124.7630259 | -2.835261359 | 0.966148948 |
| 68_S | P14BA_T1_2 | 271.9056574 | 593.6086234 | 32.69755336 | 0.326428002 | 117.4907099 | -4.083207064 | 0.967091569 |
| 71_S | P14BA_T2_1 | 445.1275362 | 390.2815776 | 38.52443522 | 0.328582301 | 90.22027409 | -7.567098373 | 0.996664915 |
| 72_S | P14BA_T2_2 | 1177.523398 | 581.9983882 | 32.8506065 | 0.306956944 | 83.94647423 | -3.866023164 | 0.996744997 |
| 75_S | P14BA_T3_1 | 526.4005063 | 640.8824265 | 29.5503396 | 0.328792093 | 99.8319649 | -3.316789416 | 0.990425323 |
| 76_S | P14BA_T3_2 | 1584.9071 | 916.8559897 | 37.09666258 | 0.382275954 | 82.71414968 | -1.503018321 | 0.991720511 |
| 80_S | P14BA_T1_1 | 787.7467735 | 698.0147886 | 31.7961658 | 0.354035716 | 104.4095114 | -3.655772935 | 0.988592241 |
| 81_S | P14BA_T1_2 | -110.0570329 | 395.0070182 | 28.63838668 | 0.262604819 | 138.5739448 | -3.203168602 | 0.958626417 |
| 84_S | P14BA_T2_1 | 1006.457905 | 505.2235993 | 39.39321324 | 0.354621701 | 83.27519147 | -6.412659817 | 0.996014058 |
| 85_S | P14BA_T2_2 | 1244.742814 | 637.2659557 | 39.92139596 | 0.313065593 | 87.13972803 | -3.625780729 | 0.990467814 |
| 88_S | P14BA_T3_1 | 1156.583436 | 784.3683481 | 36.16407135 | 0.345862268 | 87.14520232 | -2.481454515 | 0.98663858 |
| 89_S | P14BA_T3_2 | 737.4354056 | 700.2433206 | 33.75352087 | 0.315381535 | 98.68212144 | -2.418567371 | 0.977878349 |

### S7: Rate extraction comparisons

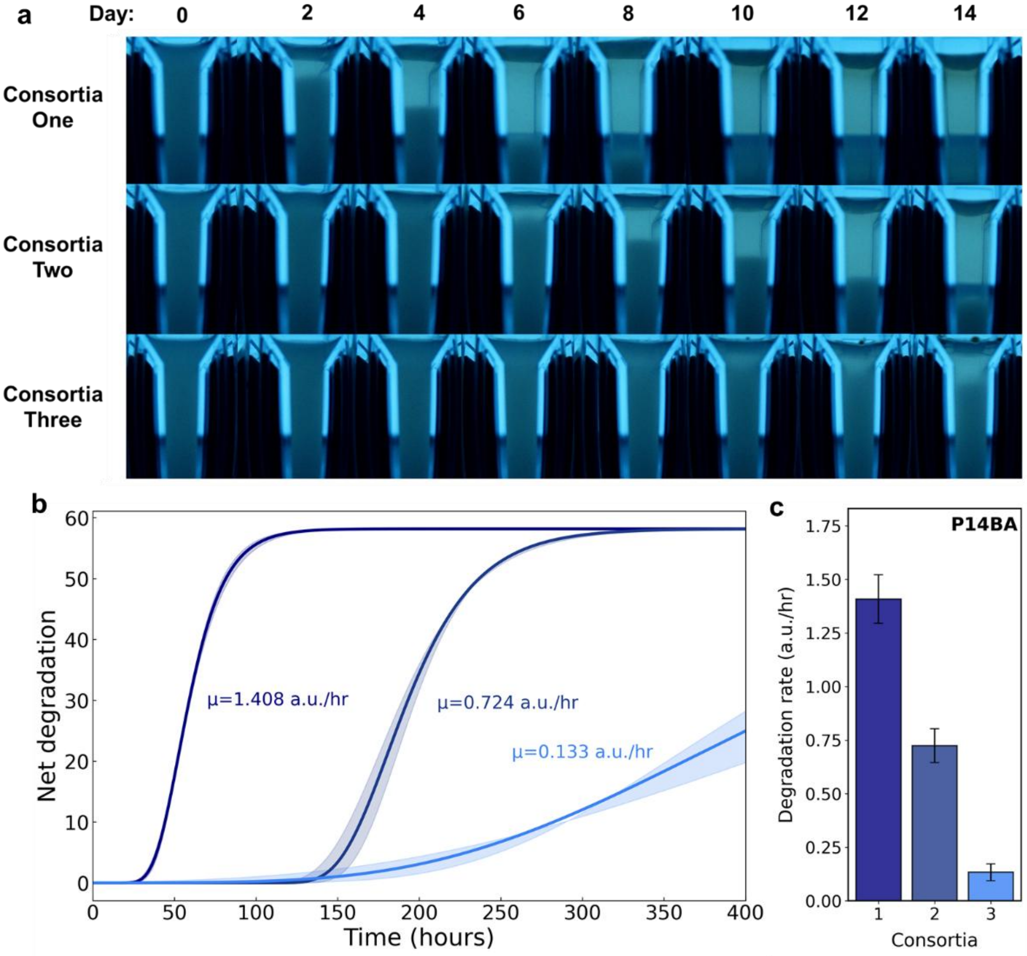


Figure S5: Three microbial consortia were tested using the automated system and degradation profiles were compared [C1: *P. stutzeri*, *P. lemoignei*, *B. subtilis*; C2: *P. stutzeri*, *A. facilis*, *B. subtilis*; and C3: *P. lemoignei*, *A. facilis*, *B. subtilis*]. (a) The raw images of these samples show the formation and spread of clear-zones over time. (b) Gompertz curves can be applied to the net degradation curves generated from each sample with error shades showing standard deviation among replicate fitting parameters ($\mu$ and $\lambda$) with defined amplitudes ($A=58.2$ a.u.) and vertical shifts ($C=0$ a.u.). (c) Statistically-significant rates can be extracted from these fits.

#### S8: Molecular weights of polymers used in this study

*Table S2: Number-average ($M_n$) and weight-average ($M_w$) molecular weights, dispersity ($Đ = M_w/M_n$) determined by GPC in HFIP.*

| Figure | Sample | $M_n$ (g/mol) | $M_w$ (g/mol) | Đ |
| --- | --- | --- | --- | --- |
| S1 | P14BA | 11,170 | 20,780 | 1.86 |
| S2 | P3HB | 12,420 | 21,190 | 1.71 |
| S3 | PBAT | 13,670 | 59,330 | 4.34 |
| S4 | PBS | 18,710 | 33,060 | 1.77 |
| S5 | PCL | 20,570 | 31,130 | 1.51 |
| S6 | PEGS | 7,099 | 17,850 | 2.51 |
| S7 | PET | 29,690 | 56,350 | 1.90 |

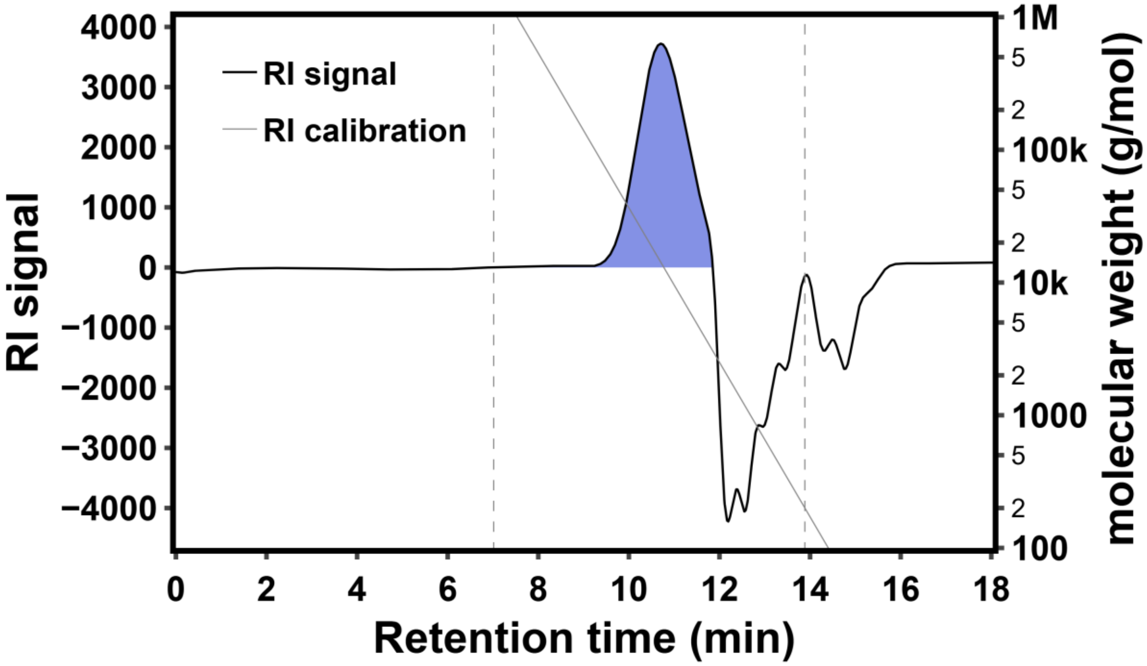


Figure S6: GPC elution trace of P14BA. The black trace is the refractive-index (RI) signal versus retention time; the shaded region is the integrated polymer peak, and the grey line is the RI molecular-weight calibration (right axis).

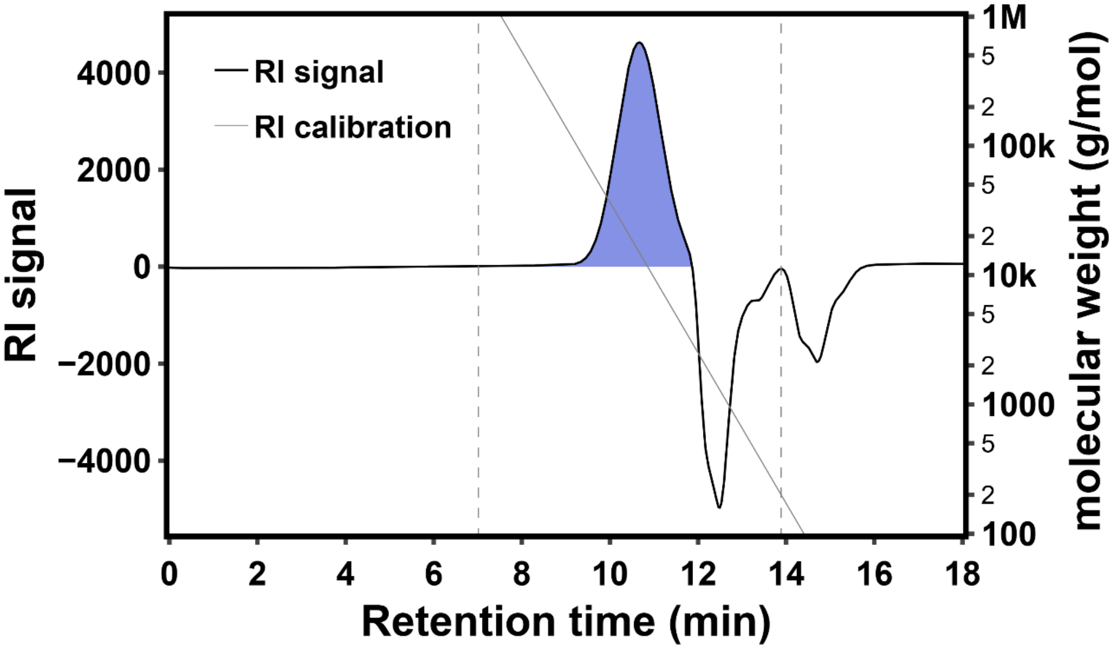


Figure S7: GPC elution trace of P3HB. The black trace is the refractive-index (RI) signal versus retention time; the shaded region is the integrated polymer peak, and the grey line is the RI molecular-weight calibration (right axis).

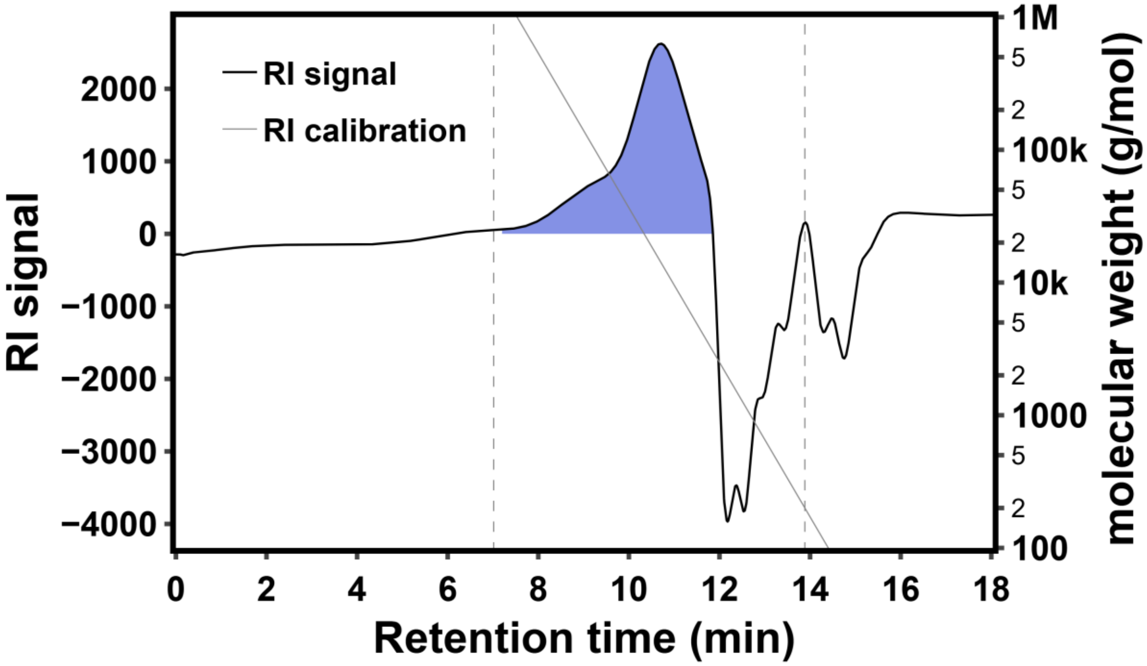


Figure S8: GPC elution trace of PBAT. The black trace is the refractive-index (RI) signal versus retention time; the shaded region is the integrated polymer peak, and the grey line is the RI molecular-weight calibration (right axis).

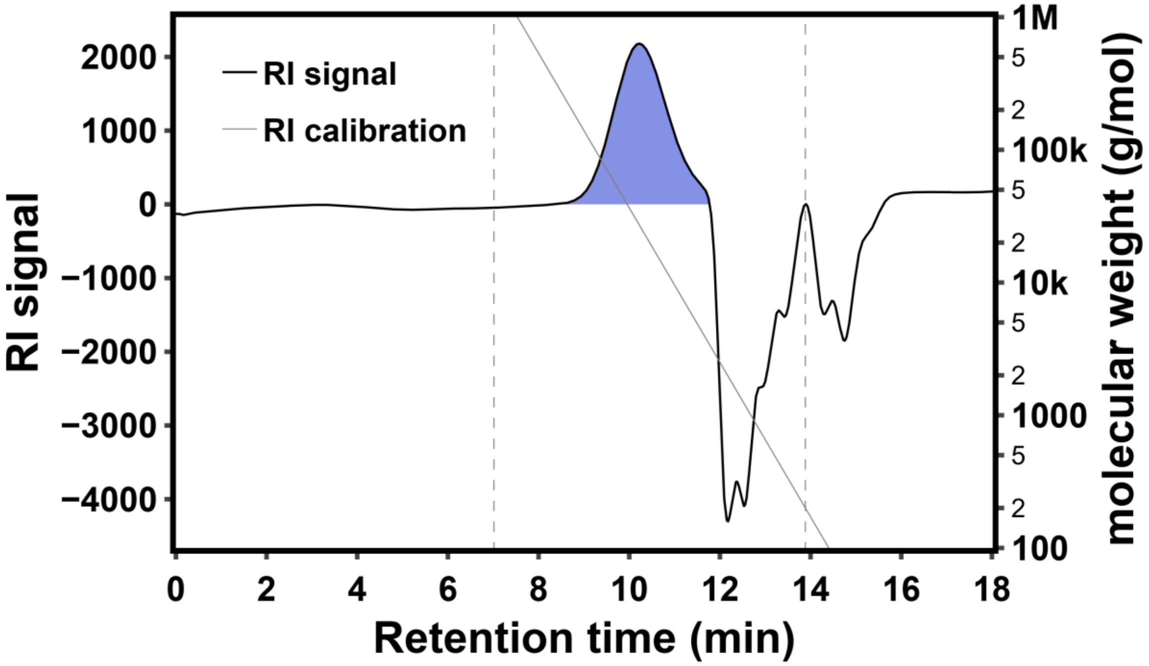


Figure S9: GPC elution trace of PBS. The black trace is the refractive-index (RI) signal versus retention time; the shaded region is the integrated polymer peak, and the grey line is the RI molecular-weight calibration (right axis).

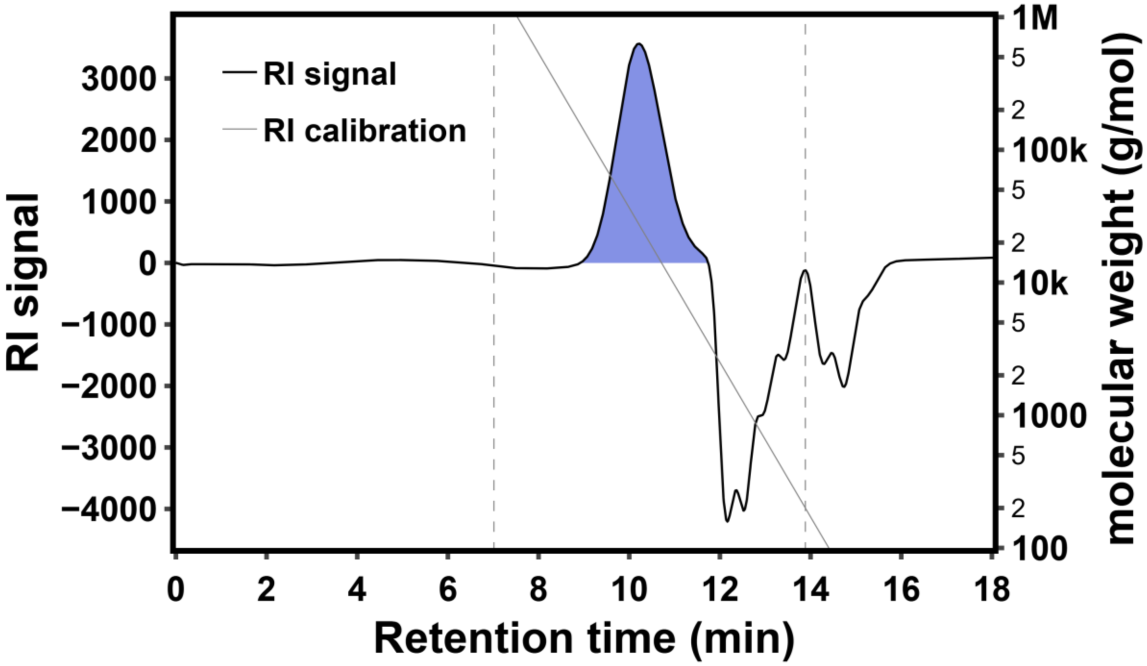


Figure S10: GPC elution trace of PCL. The black trace is the refractive-index (RI) signal versus retention time; the shaded region is the integrated polymer peak, and the grey line is the RI molecular-weight calibration (right axis).

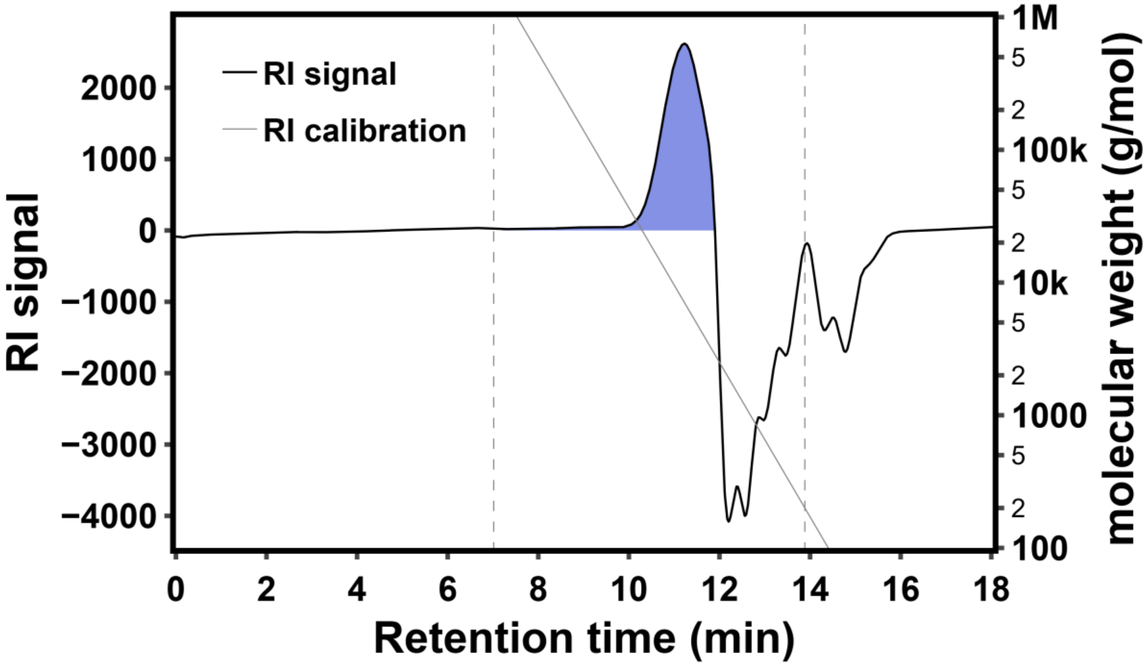


Figure S11: GPC elution trace of PEGS. The black trace is the refractive-index (RI) signal versus retention time; the shaded region is the integrated polymer peak, and the grey line is the RI molecular-weight calibration (right axis).

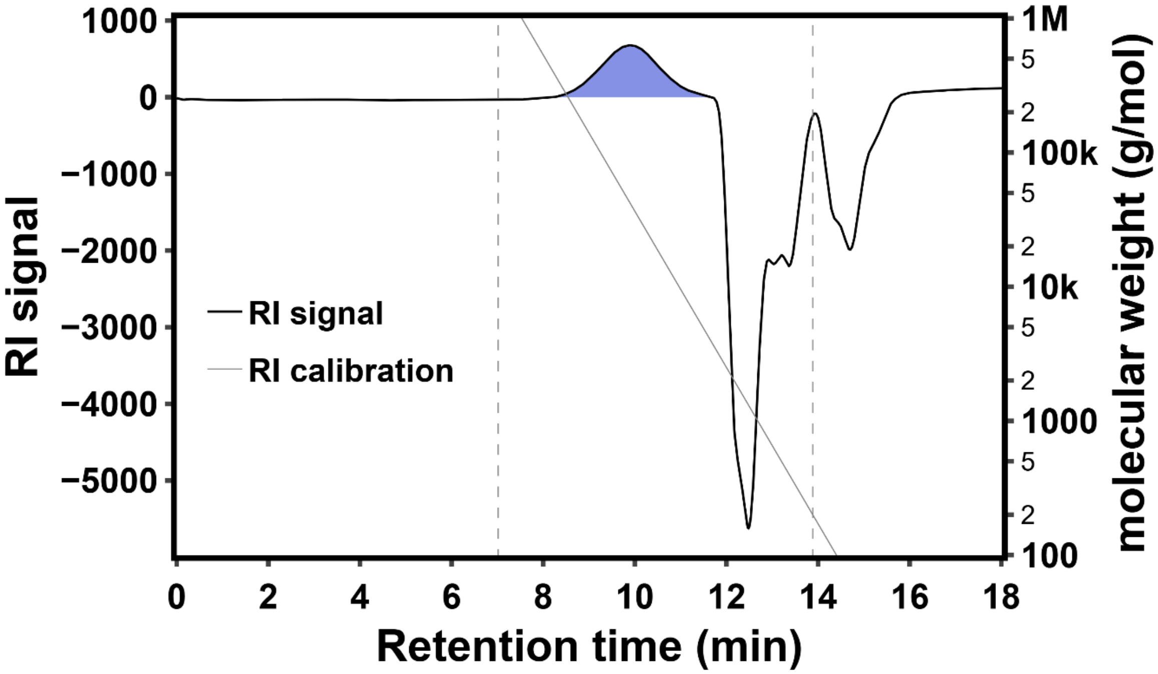


Figure S12: GPC elution trace of PET. The black trace is the refractive-index (RI) signal versus retention time; the shaded region is the integrated polymer peak, and the grey line is the RI molecular-weight calibration (right axis).

#### S9: Materials for device construction

*Table S3: Parts and materials for the device with supplier and cost information (AMZ=Amazon, McM=McMaster-Carr)*

| # | Item | Supplier | Part # | Cost | Number | Total |
|---|---|---|---|---|---|---|
| 1 | PLA filament | AMZ | B0D421Q2Q2 | $ 14.99 | 3 | $ 44.97 |
| 2 | Acylic sheet (1/8") | McM | 8505K741 | $ 9.65 | 7 | $ 67.55 |
| 3 | Acrylic Sheet (1/4") | McM | 8505K755 | $ 26.41 | 1 | $ 26.41 |
| 4 | Threaded magnet | McM | 3506K61 | $ 3.25 | 8 | $ 26.00 |
| 5 | Serrated flange nuts | McM | 93776A381 | $ 5.81 | 1 | $ 5.81 |
| 6 | Lazy susan | AMZ | B08GNQ229V | $ 15.99 | 1 | $ 15.99 |
| 7 | Plastic tapping screws | McM | 92325A311 | $ 10.45 | 1 | $ 10.45 |
| 8 | Steel hex nut | McM | 91841A013 | $ 8.60 | 1 | $ 8.60 |
| 9 | Steel pan head phillips screw | McM | 91772A289 | $ 10.29 | 1 | $ 10.29 |
| 10 | Stepper motor | AMZ | B09GKWFZSG | $ 22.98 | 1 | $ 22.98 |
| 11 | Motor screws | McM | 94629A110 | $ 9.90 | 1 | $ 9.90 |
| 12 | Shelf beam screws | McM | 92314A196 | $ 7.03 | 1 | $ 7.03 |
| 13 | Shelf beam nuts | McM | 91841A009 | $ 4.30 | 1 | $ 4.30 |
| 14 | Corner brackets | McM | 1556A24 | $ 1.12 | 16 | $ 17.92 |
| 15 | Camera | AMZ | B08CGXH9CC | $ 71.50 | 7 | $ 500.50 |
| 16 | Camera screws | McM | 91772A192 | $ 9.90 | 1 | $ 9.90 |
| 17 | Raspberry Pi 5 starter kit | AMZ | B0CRSNCJ6Y | $ 159.99 | 1 | $ 159.99 |
| 18 | Stepper motor driver | AMZ | B0CYCNFKQ5 | $ 7.99 | 1 | $ 7.99 |
| 19 | Motor AC/DC converter | AMZ | B0CJM3C41J | $ 17.09 | 1 | $ 17.09 |
| 20 | Backlights | AMZ | B00R5CDIG4 | $ 9.97 | 4 | $ 39.88 |
| 21 | Lights AC/DC converter | AMZ | B0CX8SRL76 | $ 11.99 | 1 | $ 11.99 |
| 22 | Externally powered USB hub | AMZ | B0797NZFYP | $ 42.49 | 1 | $ 42.49 |
| 23 | Hall sensor | AMZ | B0DQ4GV916 | $ 6.88 | 1 | $ 6.88 |
| | | | | | **Total:** | $ 1,074.91 |

### S10: Electronics schematics

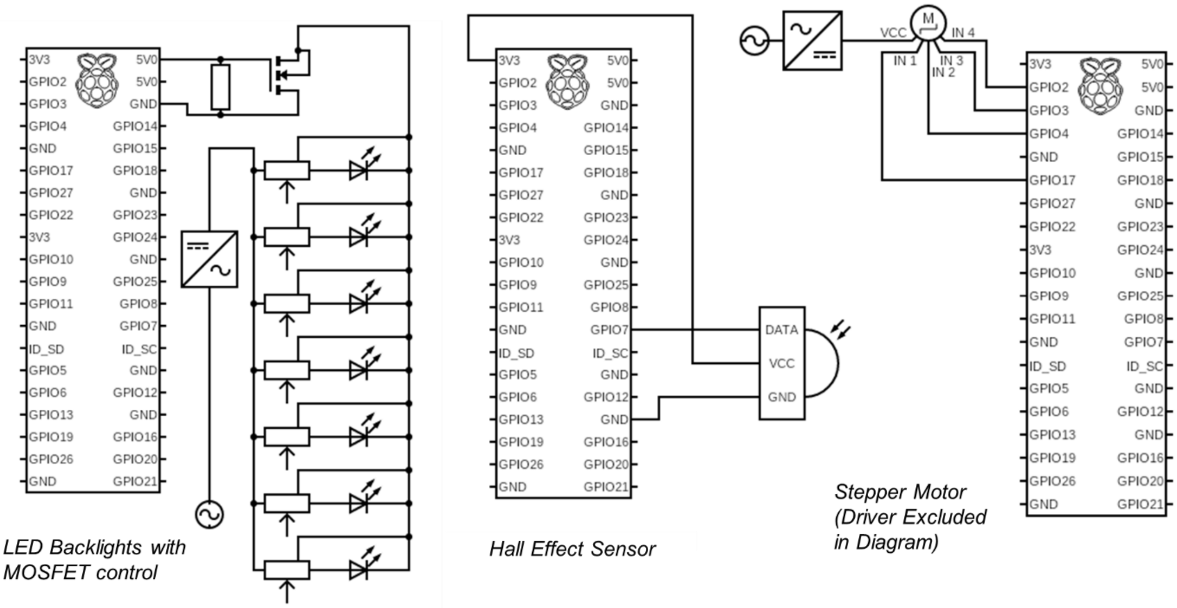


Figure S13: Electronics diagrams for the three major control systems. All diagrams are made with circuit-diagram.org.

### S11: Rotational calibration method comparisons

In order to ensure each sample is properly aligned, the number of steps between each sample must be defined for the stepper motor. Depending on the number of steps, different maximum numbers of images that maintain alignment can be achieved. For this device, a maximum of 70 samples can be loaded per level, necessitating reliable alignment through at least 70 samples. Using a fixed number of steps for this motor (Moons’ NEMA-14, 36 mm, 1.8° step angle, operated in 1/16 microstepping mode), the ideal number of steps is between 41 and 42 (Figure S14); however, this cannot be achieved with a fixed-stepping method, requiring fractional stepping.

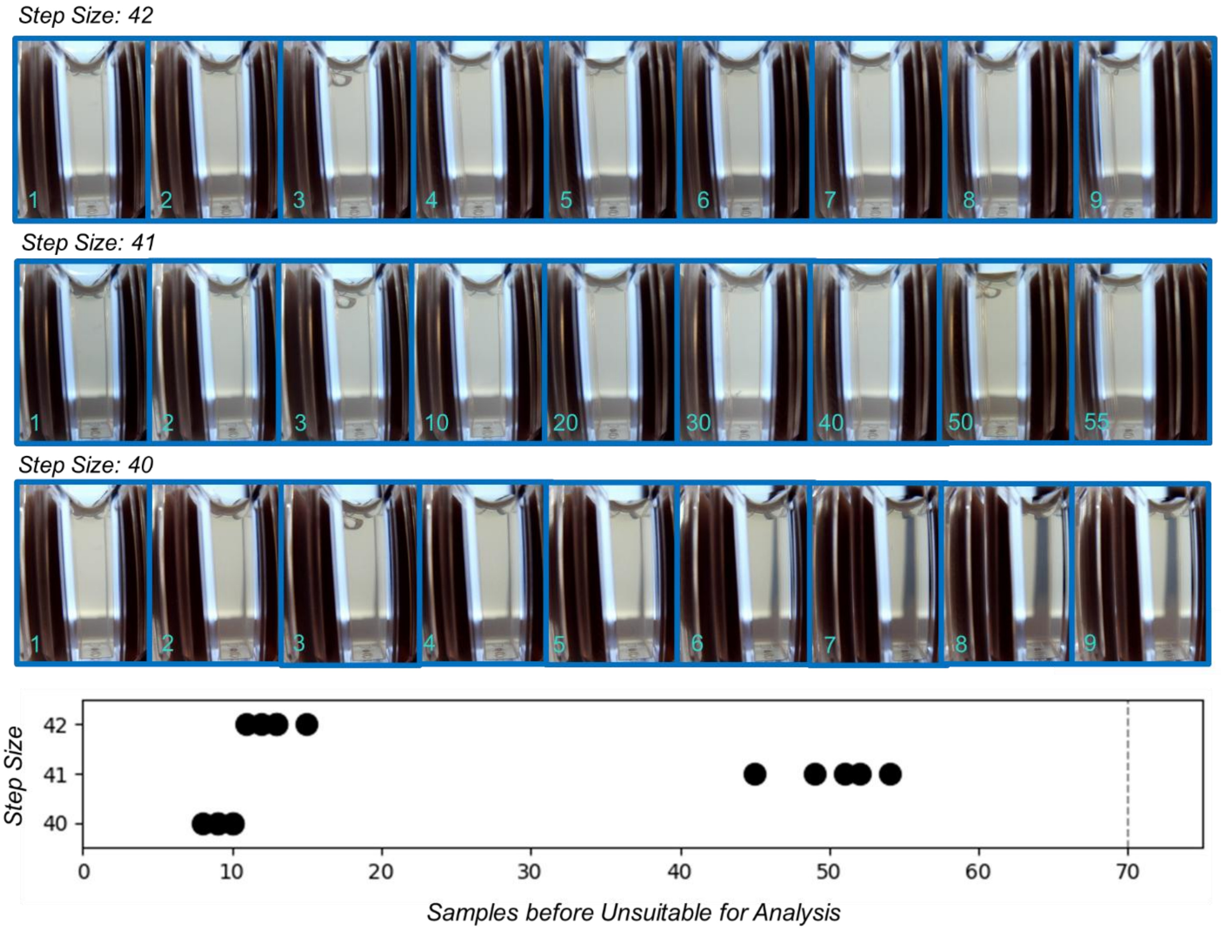


Figure S14: Comparisons of different step sized using a fixed-stepping method. The best performing step size with this method achieved proper alignment up to ~50 samples; however, to be successfully implemented the method must reliably surpass 70 samples (the maximum load for each level).

Using a variable stepping method, additional steps can be introduced after a threshold of samplings, resembling fractional stepping. To maintain the most accurate alignment, an additional single step can be introduced every 12 samples at 41 steps per sample. This maintained alignment to well over 500 samples (Figure S15).

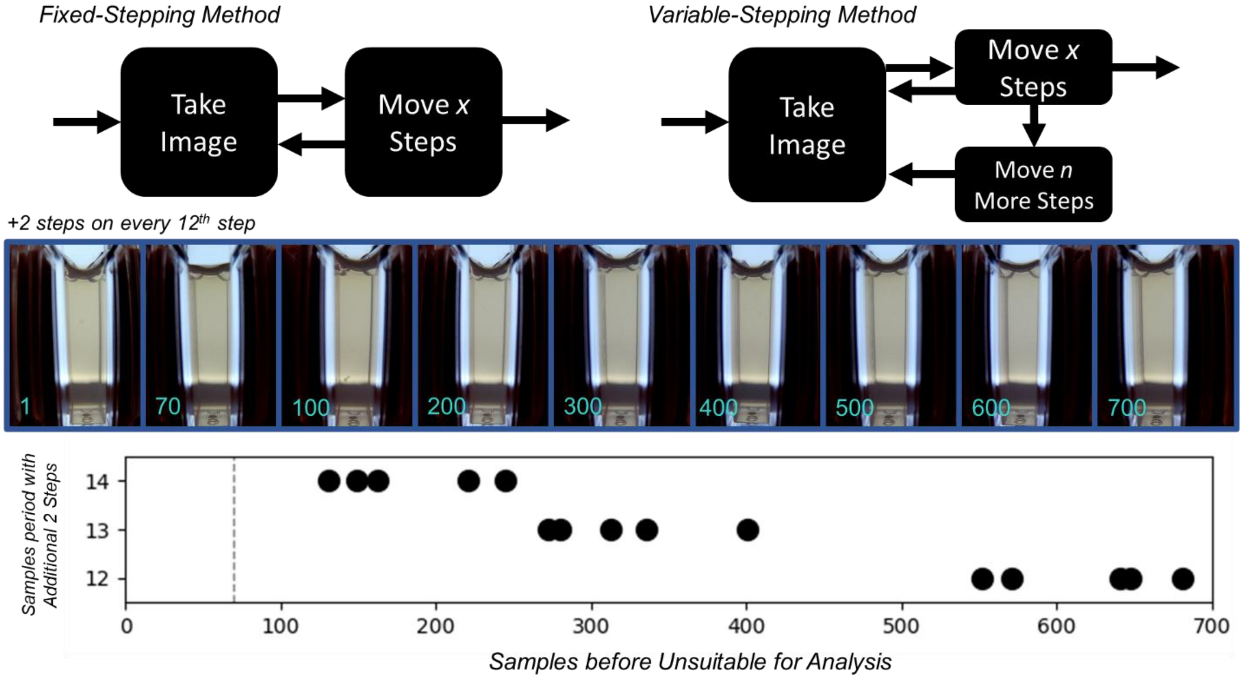



Figure S15: Comparisons of different variable stepping thresholds. By using variable-stepping, resembling fractional stepping, over 500 samples can be imaged before becoming misaligned, significantly over the required 70.

Additionally, to account for small deviations among different builds, a calibration script was developed which used the hall sensor to determine how many steps are required to complete a full rotation. This value is divided by 70 and rounded to the nearest integer to determine the base number of steps between samples. An optimization is performed to determine the threshold number of samples between 5-15 that maintain the best predicted alignment. This method and the others are compared in Figure S16.

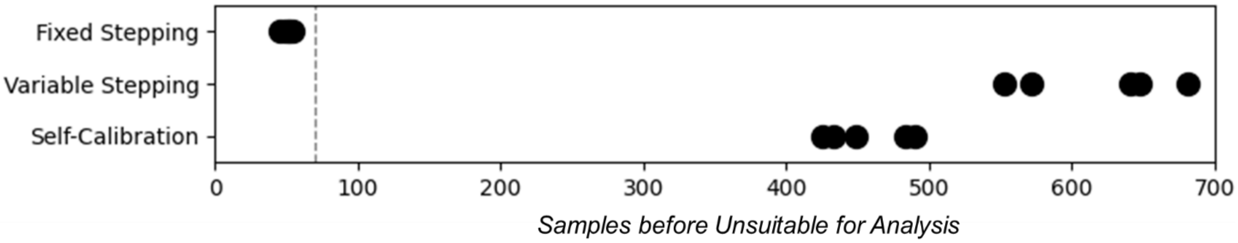


Figure S16: Comparisons of different stepping methods are compared. Variable stepping is the best performing, but self-calibration with variable stepping is the most robust and still significantly reliable for the maximum loading volume.

#### S12: Resistance effects on sample intensity

In order to control the brightness of each backlight independently, potentiometers are added in parallel splits adjacent to every light. A schematic is shown in Figure S17. Using the manual calibration script, these can be manually adjusted to ensure a very similar brightness is used for every level. Different resistances were set on the same level, and raw shading curves were generated (Figure S18).

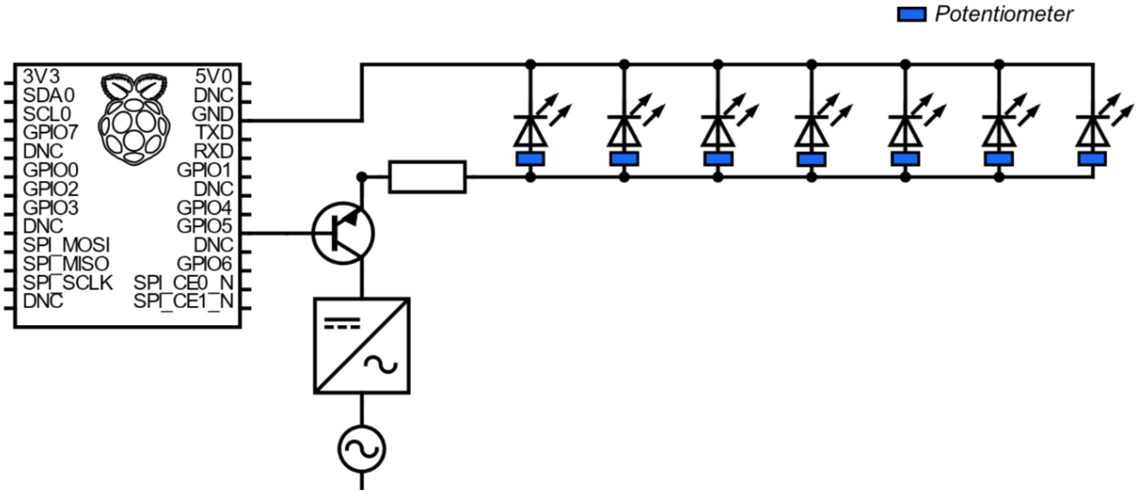



Figure S17: Schematic of potentiometer additions for level-independent brightness control. This was prepared using circuit-diagram.org.[1]

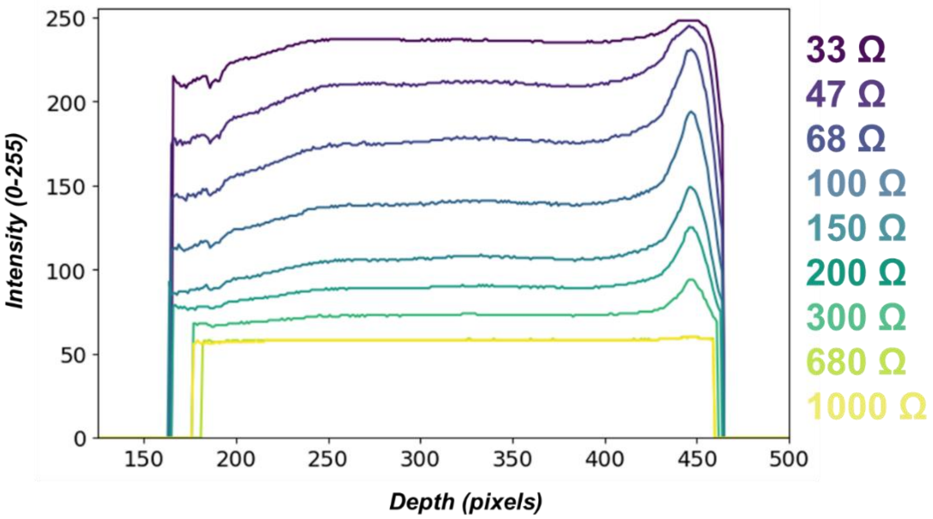



Figure S18: Raw shading curves at different potentiometer resistances for the backlight.

### S13: Operating GUI

While operating the device, the user can use an interface to input running parameters, receive real-time status updates, and control the device. A screenshot of this user interface is shown in Figure S19. This includes an input box for the location of the samples.xls file with sample information. Input boxes exist for the name of the run, the sampling frequency , the length of run (optional), target pixel intensity (200 by default), and rotational calibration frequency (optional). There is a circular graphic showing the current location of the device in its rotation, the cycle number, and the current length of run. Additionally, status updates are shown for the lights, the rotational calibration, the exposure calibration, and an output box with detailed information (all information is also stored to a log file). There is also an image of the last sample taken on the right side.

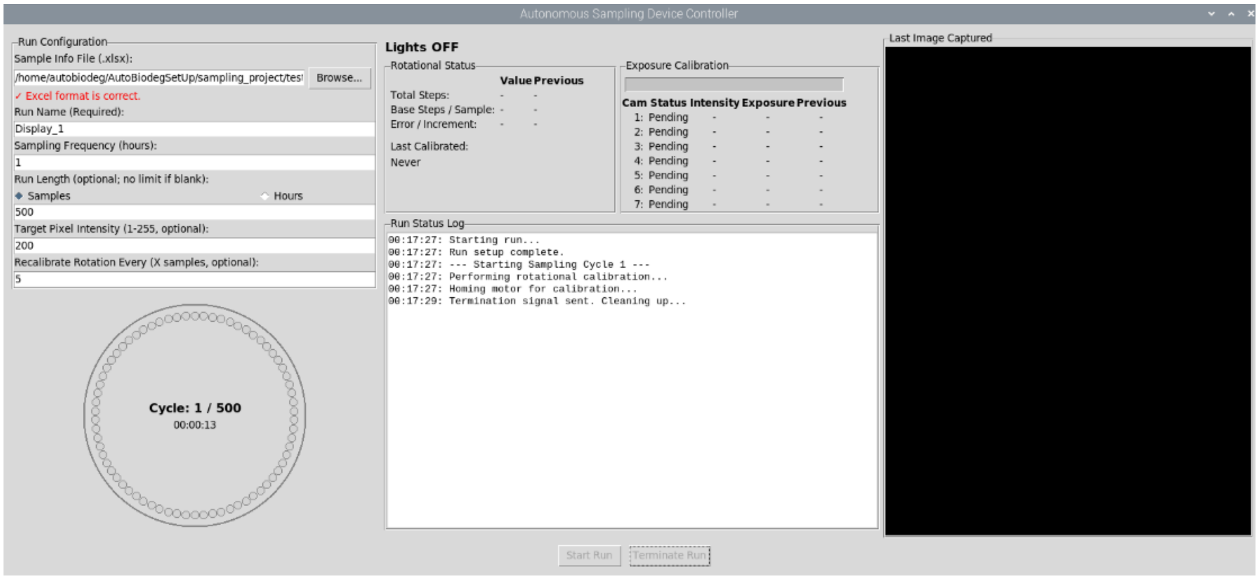


Figure S19: Operating GUI with inputs, status updates, and controls.

### S14: Analysis GUI Screenshots

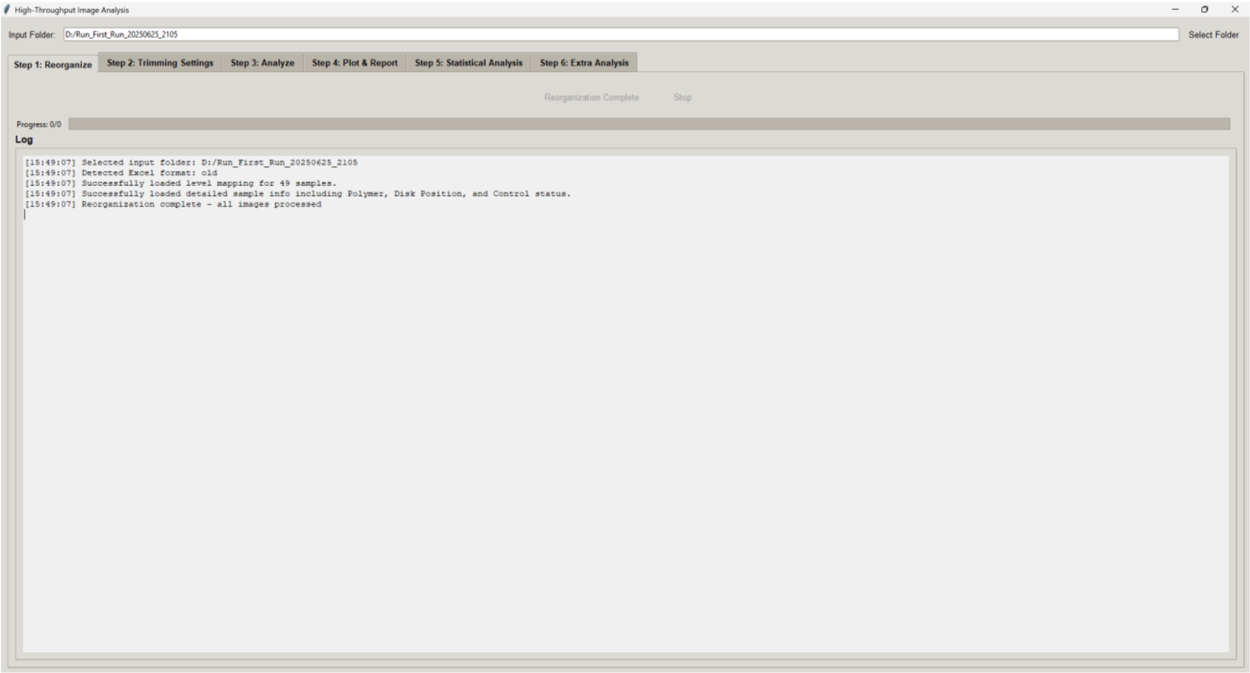


Figure S20: Reorganization tab for creating sample-based folder structures.

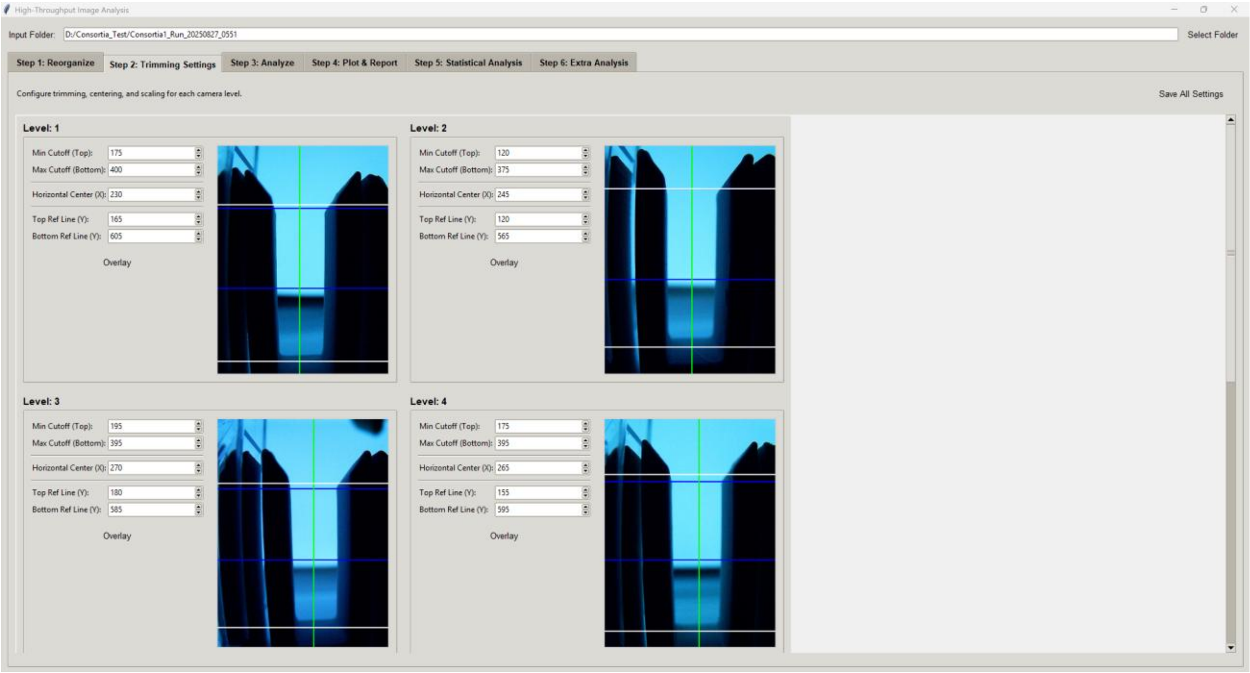


Figure S21: Trimming settings tab to define vertical cutoffs per level.

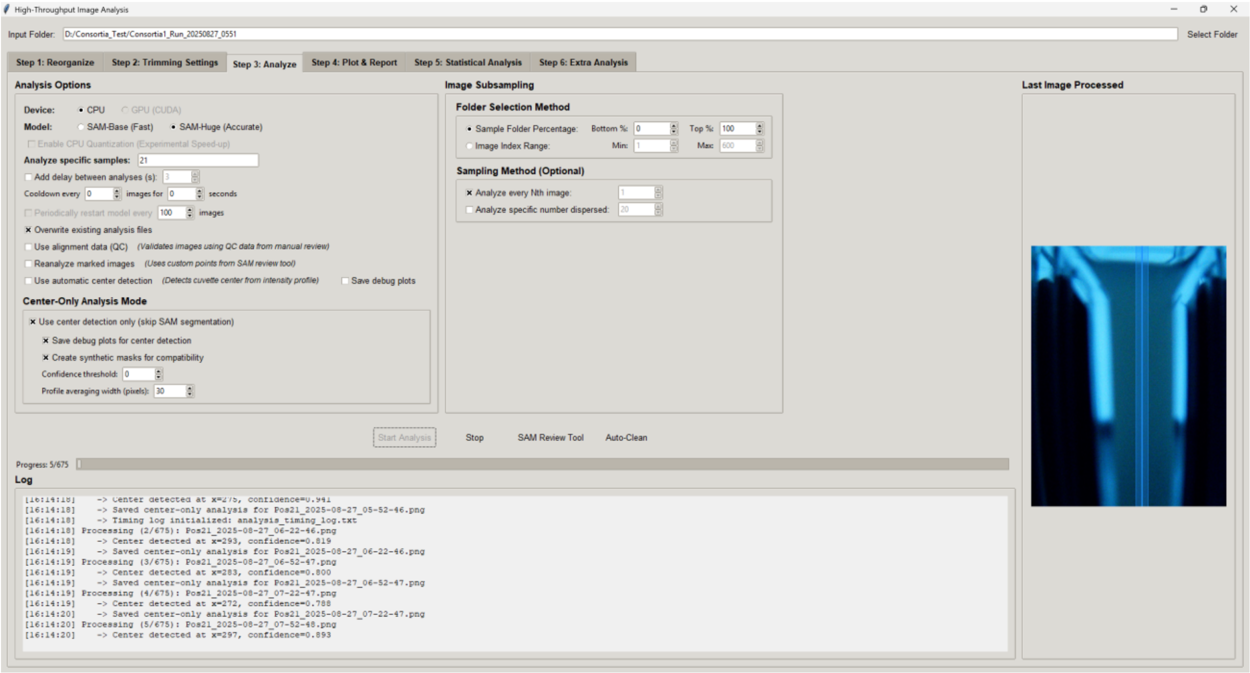


Figure S22: Analysis tab to automatically find the center of every sample.

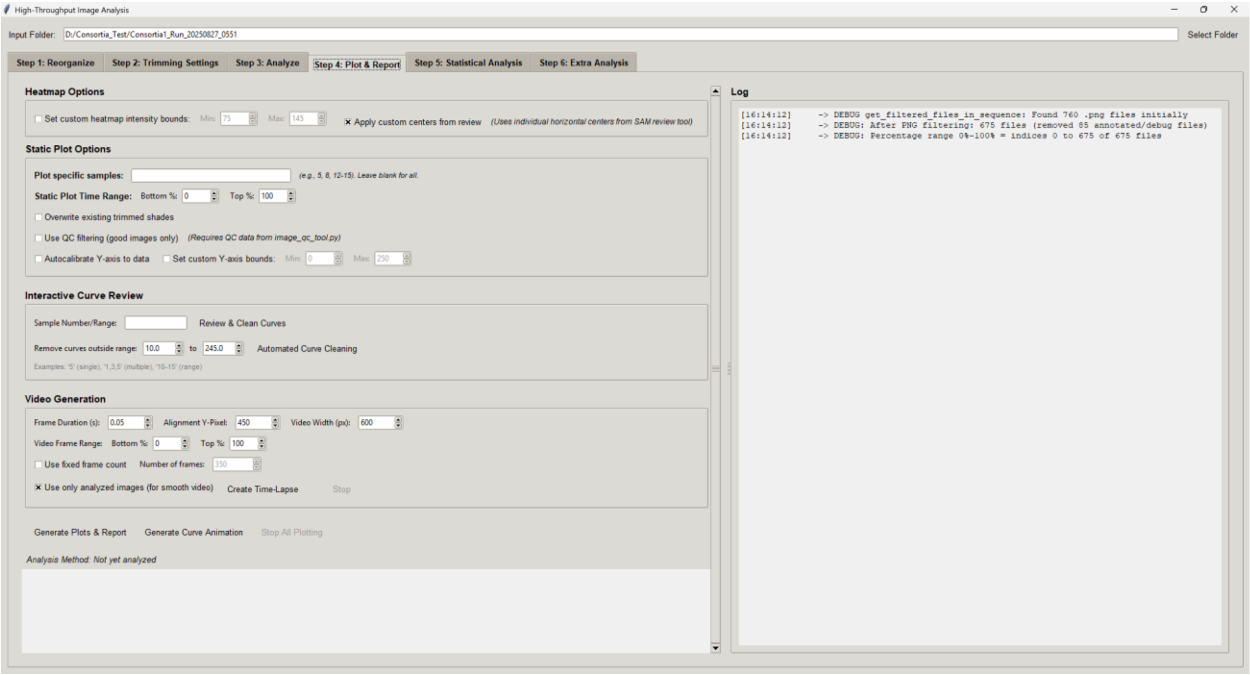


Figure S23: Plotting tab to create presentation-ready plots.

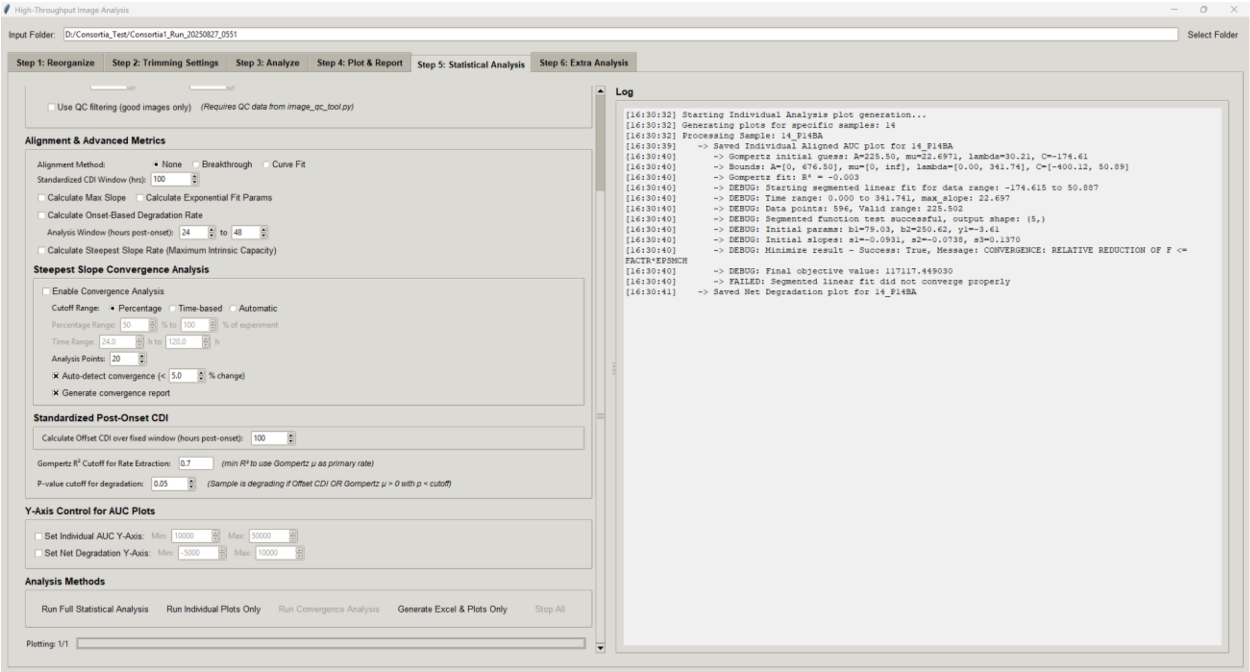


Figure S24: Statistical analysis tab to perform comparisons and identify biodegradation and degradation parameters.

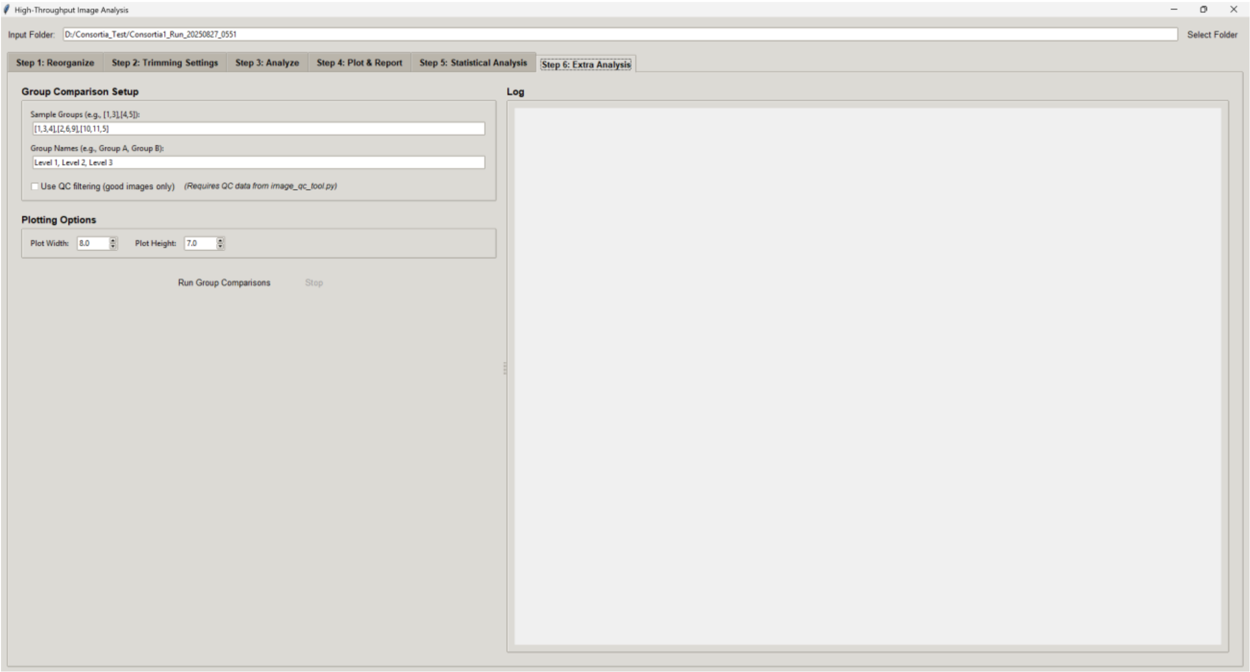


Figure S25: An additional analysis tab was created for batch analysis and comparisons.

### S15: Growth media compositions

*Table S4: Growth media compositions used throughout this study.*

| LB[a] | Nutrient Broth (NB)[b] | Pseudomonas Medium[c] | MSM2 Medium |
| --- | --- | --- | --- |
| 10 g of tryptone<br>5 g of yest extract<br>10 g of sodium chloride<br>1 L of distilled water | 1 g glucose<br>15 g peptone<br>6 g sodium chloride<br>3 g yeast extract<br>1 L of distilled water | 2.56 g $K_2HPO_4$<br>2.08 g $KH_2PO_4$<br>1 g $NH_4Cl$<br>0.5 g $MgSO_4 \cdot 7H_2O$<br>1 L distilled water | 1 g $(NH_4)_2SO_4$<br>2 g $KH_2PO_4$<br>7 g $K_2HPO_4$<br>0.1 g $MGSO_4*7H_2O$<br>0.01 g $FeSO_4*7H_2O$<br>0.0001 g $CuSO_4*5H_2O$<br>0.001 g $ZnSO_4*7H_2O$<br>0.002 g $MnSO_4*6H_2O$<br>1 L water |

(a) LB Broth (Miller) Powder microbial growth medium Luria Broth https://www.sigmaaldrich.com/US/en/product/sigma/l3522?utm_source=google&utm_medium=cpc&utm_campaign=8691857236&utm_content=90305646187&gclid=Cj0KCQjw1qO0BhDwARIsANfnkv-aybKTE9q222WFVfWXXuZS9IabvimCmmIJ4GelH9N-K62gsY7lDVEaAo4kEALw_wcB

(b) Nutrient Broth - Standard 1 NB https://www.sigmaaldrich.com/US/en/product/sial/70122

(c) ATCC: Pseudomonas Medium 179 https://www.atcc.org/search#q= ATCC Medium 179%3A Pseudomonas medium&sort=relevancy&numberOfResults=24
